# A Potent Lariat Peptide that Selectively Inhibits the SARS–CoV–2 Papain-Like Protease

**DOI:** 10.64898/2026.12.09.772549

**Authors:** Sven Ullrich, Haruo Aikawa, Lennart Brewitz, Simeon D. Draganov, Sofia Schönbauer Huamán, Maxwell Sigal, Taylah Andrews-Clark, Petra Lukacik, Claire Strain-Damerell, Martin A. Walsh, Adán Pinto-Fernández, Christopher J. Schofield, Hiroaki Suga

## Abstract

The severe acute respiratory syndrome coronavirus 2 (SARS-CoV-2) papain-like protease (PL^pro^) is essential for replication and counteracts host immune signaling, making it an attractive yet underexploited antiviral target. Here we report the use of random non-standard peptides integrated discovery (RaPID) to identify thioether-linked macrocyclic peptide inhibitors of SARS-CoV-2 PL^pro^. Affinity selection campaigns yielded eleven PL^pro^-targeted macrocycles with nanomolar binding affinities, several of which efficiently inhibited PL^pro^ *in vitro*. The distinct lariat peptide **PL8** was the most potent PL^pro^ inhibitor identified (IC_50_ ∼ 0.38 μM), with structure-activity relationship studies demonstrating that both its cyclic and linear components are essential for PL^pro^ inhibiton. Alanine scanning identified key residues for inhibition, including the amino acids V2 and L4 located within the cyclic part of **PL8**. None of the macrocycles showed potential off-target inhibition of the human ubiquitin-specific protease 18 (USP18), which like PL^pro^ is a nucleophilic cysteine enzyme, even at a concentration exceeding the PL^pro^ IC_50_ of **PL8** by >50-fold. Computational docking poses, filtered for PL^pro^ contacts involving the experimentally identified V2L4 motif, inform on the binding mode of **PL8**. The RaPID-derived macrocycles identified in this study are promising starting points for the development of selective PL^pro^-targeting COVID-19 antiviral drugs.

**Graphical Abstract:** 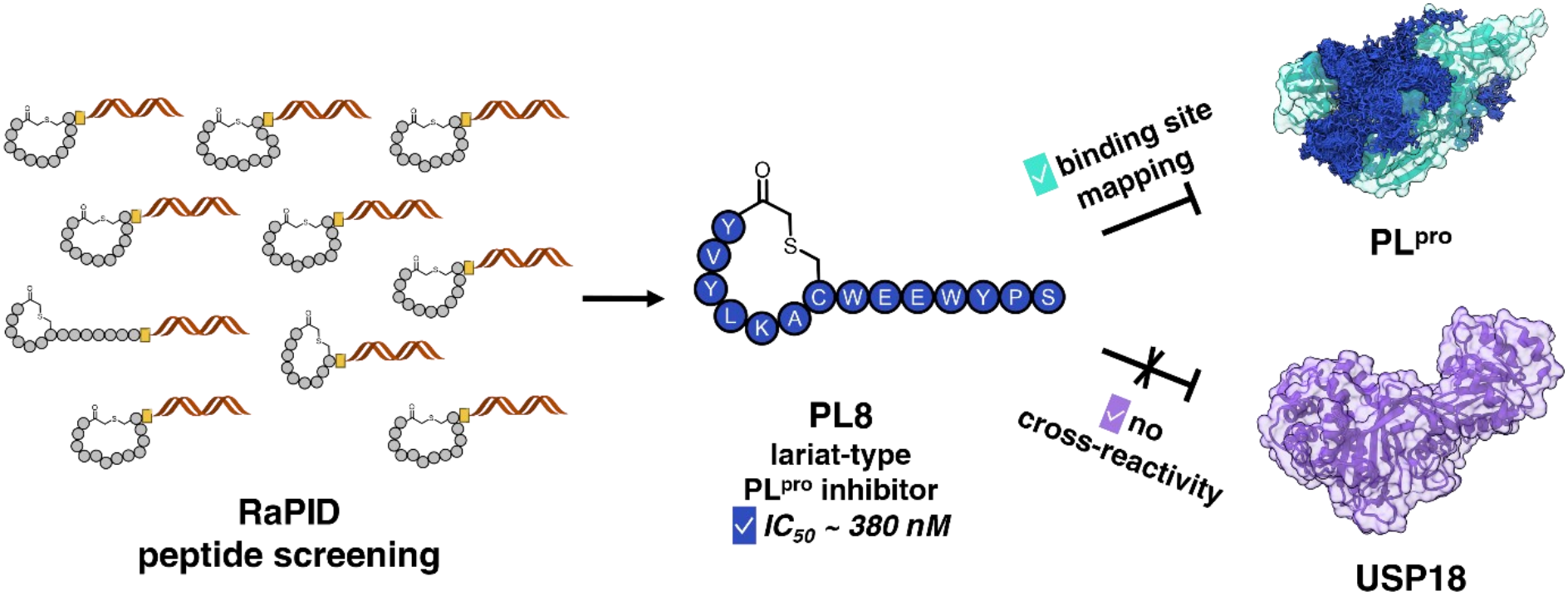

## Introduction

Coronaviruses have repeatedly emerged as major threats to human health.^[1–2]^ The coronavirus replication cycle depends on the proteolytic processing of the virus-encoded polyproteins 1a/1ab (pp1a/1ab), which liberates key factors required for viral propagation.^[3–4]^ Pathogenic betacoronaviruses, such as the severe acute respiratory syndrome coronavirus 2 (SARS-CoV-2), encode two essential nucleophilic cysteine proteases that mediate this maturation process: the main protease (M^pro^) and the papain-like protease (PL^pro^).^[3–4]^ Of these, M^pro^ catalyzes most cleavage events of pp1a/1ab, and it has consequently become a major focus of coronavirus drug discovery.^[5–8]^ The successful development of the M^pro^-targeting antivirals nirmatrelvir and ensitrelvir supports the clinical value of protease inhibitors in COVID-19 therapy, providing a strong rationale for pursuing PL^pro^ as an additional drug target,^[7–10]^ given the recognized need for improved anti-SARS-CoV-2 drugs.^[11–13]^

PL^pro^ is also essential for viral replication and fulfills multifaceted roles.^[10, 14–17]^ PL^pro^ is a domain of the non-structural protein 3 (nsp3) and is directly involved in the release of nsp3, nsp2 and nsp1 from pp1a/1ab.^[14–15]^ Importantly, PL^pro^ also catalyzes removal of interferon-stimulated gene 15 (ISG15) and ubiquitin (Ub) from protein conjugates, thereby modulating the host immune response.^[18]^ Inhibition of PL^pro^ could therefore suppress both viral replication and immune evasion, offering a dual mode of antiviral action.^[14, 18]^

Compared with the relatively deep, well-defined substrate binding pocket of M^pro^, PL^pro^ has an extended, shallower substrate recognition surface that narrows toward the active site, potentially complicating the discovery of potent and selective small molecules targeting PL^pro^,^[5, 16, 19–21]^ though active-site targeting PL^pro^ inhibitors are described.^[22]^ Rather than engaging the active site of PL^pro^, the pioneering small-molecule inhibitor GRL0617 (*K*_i_ 1 μM) and more potent derivatives developed by Wang and co-workers (*K*_i_ 10 nM) bind via interactions with blocking loop 2 (BL2) at the active site entrance.^[23–28]^ Targeting this region may also help in developing selectivity, which is an important consideration in PL^pro^ inhibitor design, including due to the presence of structurally related human host deISGylating enzymes such as the nucleophilic ubiquitin-specific protease 18 (USP18).^[23–31]^ Recent work has demonstrated that substrate-selective inhibition of PL^pro^ might be feasible with heteroaromatic small-molecules, though the selectivity of these over human deubiquitinases is unclear.^[32]^

The surface topography and different substrate-interacting features of PL^pro^ suggest that it may be particularly amenable to amino acid-containing inhibitors, including conformationally constrained peptides.^[29, 33–34]^ To the best of our knowledge, however, such approaches remain underexplored, with only one reported strategy for cyclic peptide-based PL^pro^ inhibitors relying on conjugation of GRL0617.^[24, 35–37]^

Owing to their capacity to engage relatively featureless and/or extended protein interfaces, macrocyclic peptides are of growing interest in drug discovery.^[34, 38–39]^ Translation-based display technologies, predominantly mRNA display and phage display methods, enable access to a very large and diverse chemical space formed by structurally constrained peptides.^[40–43]^ The random non-standard peptides integrated discovery (RaPID) platform, which couples the flexizyme technology with mRNA display, has enabled the discovery of high affinity protein modulators from diverse *de novo* peptide libraries exceeding 10^12^ members.^[44–47]^ Genetic code reprogramming enables ribosomal incorporation of non-proteinogenic building blocks, increasing the chemical and structural diversity of peptide libraries and enabling methodologies such as spontaneous cyclization and conformational rigidification through backbone alterations.^[47–50]^ RaPID selections have previously produced high-affinity modulators of COVID-19 drug targets, including SARS-CoV-2 M^pro^ and the spike protein.^[51–59]^ Here we report the *de novo* discovery of macrocyclic peptide inhibitors of SARS-CoV-2 PL^pro^ using the RaPID system.

## Results

### RaPID of SARS-CoV-2 PL^pro^ macrocyclic peptide ligands

To identify macrocyclic peptide ligands of SARS-CoV-2 PL^pro^, we performed parallel RaPID selections (**Figure 1a**), using libraries with *N*-chloroacetyl-D-tyrosine or *N*-chloroacetyl-L-tyrosine as initiator amino acids to promote spontaneous thioether macrocyclization with a distal cysteine residue.^[60–62]^ For each selection, the designated library was transcribed, ligated to a puromycin linker, translated *in vitro* with genetic reprogramming, and reverse transcribed to generate >10^12^ cyclic peptide–mRNA:cDNA conjugates. Subsequently, affinity selection against Avi-tagged, *in vivo* biotinylated SARS-CoV-2 PL^pro^ (**Figure S1**) immobilized on streptavidin-coated magnetic beads was performed to enrich target-binding peptides. Each library was pre-screened against plain beads to remove non-specific binding sequences, with exception of the first round, after which the libraries were incubated with the immobilized target. The beads were subsequently washed, and the protein-bound fraction was eluted, with the recovered cDNA amplified for the next round of selection.

**Figure 1.**
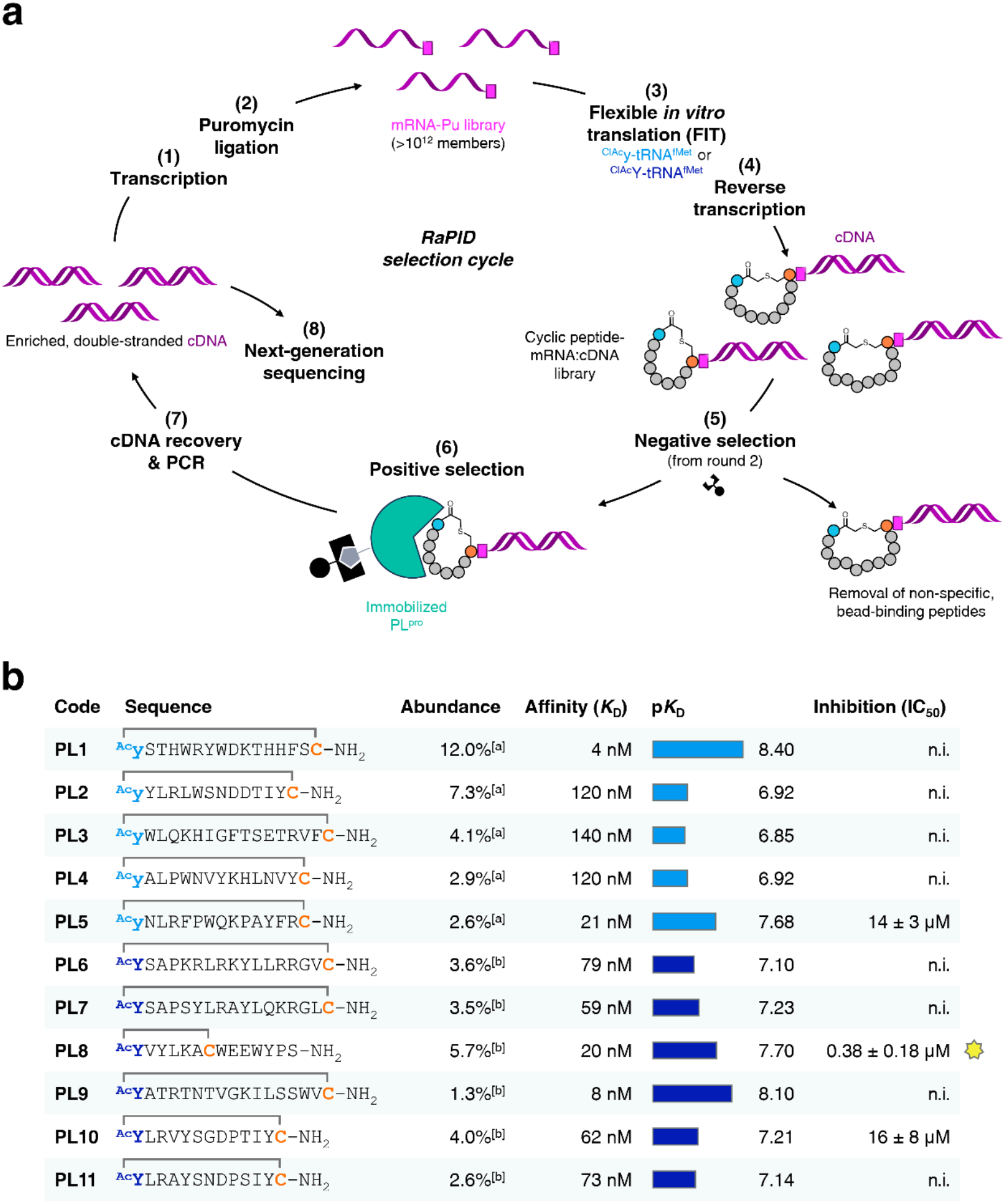
The RaPID platform identifies potent cyclic peptide inhibitors of SARS-CoV-2 PL^pro^. (a) Schematic representation of the RaPID workflow. (b) Sequences and cyclization patterns of **PL1–PL11** including their abundance (%), binding affinities (*K*D and p*K*D), *in vitro* PL^pro^ inhibition potencies (μM). In the sequences, y denotes _D_-tyrosine and Y denotes _L_-tyrosine. Abundance: enrichment in the NGS evaluation of the ^[a]^ _D_-tyrosine library selection round 4 or the ^[b]^ _L_-tyrosine library selection round 5. p*K*D: negative base 10 logarithm of *K*D in molar units and is represented by bars (light blue: _D_-tyrosine series, dark blue: _L_-tyrosine series). The star represents the most potent inhibitor **PL8**. n.i. = no inhibition under the tested conditions. Inhibition potency was measured by SPE-MS employing purified wild-type PL^pro^ and the branched peptide IRF3-ISG15 as the substrate.^[32, 64]^

Following four and five selection rounds, respectively (**Figure S2**), next-generation sequencing (NGS) revealed the emergence of several enriched sequence families, from which eleven candidate inhibitors (**PL1**–**PL11**) were selected for experimental evaluation (**Figure 1b**). Consistent with their assignment to respective sequence families, peptide pairs **PL6**/**PL7** and **PL10**/**PL11** shared partial sequence identity. Notably, the NGS-identified sequence of **PL8** contained an internal cysteine residue in addition to the invariant cysteine in the C-terminal region that is determined by the library design (**Figure S3**). Because the chloroacetyl group of the initiator amino acid generally reacts with the more proximal cysteine in preference to more distal ones,^[63]^ the *in vitro*-translated peptide **PL8** was anticipated to have cyclized with a lariat topology, forming a macrocycle with the internal N-terminal cysteine residue.

### Synthesis and SPR characterization of enriched cyclic peptides

The selected hit sequences were synthesized by Fmoc-based solid-phase peptide synthesis on Rink amide resin. Incorporating an N-terminal chloroacetyl group enabled intramolecular thioether cyclization after sidechain deprotection and resin cleavage. For the chemical synthesis of **PL8**, the distal invariant cysteine residue, which was predicted not to participate in cyclization in the *in vitro* translation system,^[63]^ was replaced by a serine residue to enable formation of a single defined lariat species. Following cyclization, the synthesized peptide macrocycles **PL1**–**PL11** were purified by reverse-phase high-performance liquid chromatography (HPLC; **Figure S4**) and evaluated for PL^pro^ binding by surface plasmon resonance assays (SPR; **Figure S5**). The SPR results revealed strong binding of **PL1–PL11** to the immobilized PL^pro^, with affinity constants (*K*_D_) ranging from 4 to 140 nM (**Figure 1b**). Among them, the lariat peptide **PL8** displayed a *K*_D_ of 20 nM.

Given their nanomolar affinity, **PL1**–**PL11** were evaluated for their effects on wild-type PL^pro^ activity, using an established solid phase extraction coupled to mass spectrometry (SPE-MS) based assay for inhibition of recombinant PL^pro^ turnover using a branched peptide, derived from the sequence of human interferon regulatory factor 3 (IRF3) post-translationally modified with ISG15 (IRF3-ISG15), as the substrate.^[32, 64]^

### In vitro inhibition by cyclic hit peptides

Analysis of dose-response curves from the SPE-MS inhibition assays^[32, 64]^ (**Table S3**) revealed that **PL5** (IC_50_: 14 ± 3 μM) and **PL10** (IC_50_: 16 ± 8 μM) displayed half-maximal inhibitory concentration (IC_50_) values in the micromolar range. Notably, the lariat peptide **PL8** was substantially more potent, exhibiting sub-micromolar inhibition potency (IC_50_: 0.38 ± 0.18 μM). The remaining cyclic peptides showed no inhibition at the tested concentrations (**Figure 1b**). **PL8** displayed the highest affinity among the inhibitory macrocycles whereas the tighter binding **PL1** and **PL9** did not inhibit PL^pro^. Thus, inhibitory potency did not directly correlate with binding affinity. This observation is, however, consistent with the binding-based enrichment of RaPID selections, which do not inherently favor inhibitory ligands. The reported PL^pro^ inhibitor GRL0617 served as an internal control, revealing that **PL8** inhibited ∼6-fold more efficiently (**Table S3**). The ability of the PL^pro^-inhibiting macrocycles **PL5**, **PL8** and **PL10** to inhibit the pp1a/1ab-processing activity of PL^pro^ was additionally evaluated using a pp1a/1ab-derived linear peptide^[65–66]^ instead of the branched IRF3-ISG15 peptide as the substrate in the SPE-MS assays. The results reveal that **PL5**, **PL8** and **PL10** inhibit the pp1a/1ab-processing and deISGylase activities of PL^pro^ with similar potency (**Table S3**).

### Importance of the lariat structure of PL8

The distinctive lariat topology of **PL8**, combined with its strong PL^pro^ binding affinity and inhibitory potency, motivated further investigation into the structural requirements for its activity (**Figure 2a**). We first evaluated the analogue **PL8-CYC(1**–**14)**, in which cysteine and serine are swapped (C7S/S14C) to redirect thioether formation to the C-terminal end. This larger macrocycle was not observed to bind to PL^pro^ in the SPR assay and did not inhibit in the MS-based assay. Neither the isolated cyclic region **PL8**-**DEL(8**–**14)** nor the linear tail **PL8**-**DEL(1**–**7)** retained detectable inhibition (**Figure 2b**). These observations imply that the lariat architecture of **PL8** is required for potent PL^pro^ binding and inhibition.

**Figure 2.**
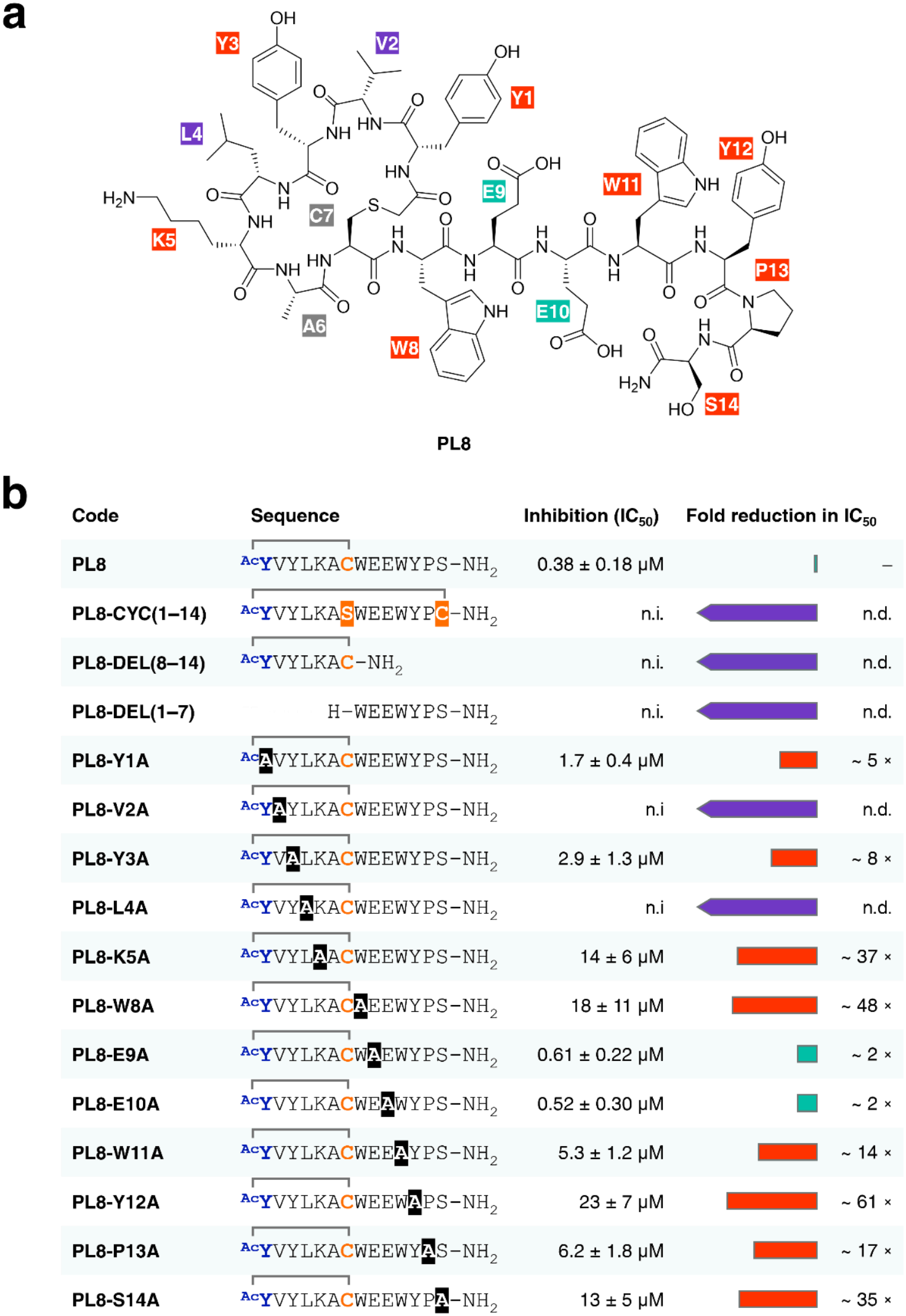
Lariat peptide inhibitor **PL8**. (a) Structure of **PL8**. (b) Structure-activity relationship of **PL8** using truncations and alanine scanning, highlighting inhibitory potency reduction with bars. Inhibition potency was measured by SPE-MS employing purified wild-type PL^pro^ and the branched peptide IRF3-ISG15 as the substrate.^[32, 64]^ The black box marks the position of the alanine substitution in each sequence. Bar colors represent the size of the potency loss (purple: no inhibition detected, so the fold change could not be determined; red: more than ∼2-fold reduction, with bar length scaled logarithmically to the fold change; green: ∼2-fold reduction or less).

### Systematic alanine mutagenesis of PL8

Next, systematic alanine substitution of **PL8** was performed to assess the contribution of each residue to PL^pro^ inhibition. Each non-alanine, non-cysteine residue within **PL8** was individually replaced with alanine (Ala, A) and the inhibition of the resulting twelve **PL8** variants was evaluated using the SPE-MS-based assay with the branched IRF3-ISG15 peptide as the substrate (**Figure 2b**). Interestingly, Ala-substitution of the V2 and L4 residues within the macrocycle abolished inhibition, which was also the case with a pp1a/1ab-derived linear peptide as the SPE-MS assay substrate (**Table S3**). Ala-substitution of the Y3 residue in between the V2 and L4 residues, and of Y1 and K5 flanking this segment, reduced potency 8-, 5- and 37-fold, respectively.

Most residues in the C-terminal tail (residues 8–14) also appeared to be important, with W8A, W11A, Y12A, P13A and S14A manifesting 14- to 61-fold reductions in potency. By contrast, the E9A and E10A substitutions had little effect on inhibitory potency under the tested conditions, displaying roughly two-fold increases in IC_50_. Therefore, potent PL^pro^ inhibition by the lariat peptides depends on residues distributed across both the ring and tail components, supporting the importance of the lariat architecture.

### Selectivity of macrocyclic PL^pro^ inhibitors against USP18

Given that deISGylation is the major reported host-directed activity of PL^pro^,^[16, 67]^ the selectivity of **PL8** was assessed against the principal human ISG15 deconjugase, i.e., USP18.^[68]^ Activity based profiling was performed in interferon alpha-2 (IFN-α2) stimulated HAP1 cell lysates using the reported ISG15-propargylamide (ISG15-PA) probe that covalently labels the catalytic cysteine of deISGylating enzymes.^[69–70]^ Immunoblot analysis showed that preincubation of cell lysates with **PL1**–**PL11** at 20 μM did not reduce probe labeling of either USP18 isoform or other probe reactive deISGylating enzymes for any of the tested macrocyclic peptides, including PL^pro^ inhibitors **PL5**, **PL8** and **PL10** (**Figure 3**). Lariat **PL8** therefore manifests high selectivity for PL^pro^ inhibition over host USP18/deISGylating enzyme inhibition (no detectable inhibition at >50-fold its PL^pro^ IC_50_), which may be consistent with selectivity over other human deubiquitinases. This finding is particularly relevant given that SARS-CoV-2 PL^pro^ preferentially targets ISG15 over ubiquitin and that its deISGylase activity is required for viral viability, unlike its deubiquitinase activity.^[67, 71–72]^

**Figure 3.**
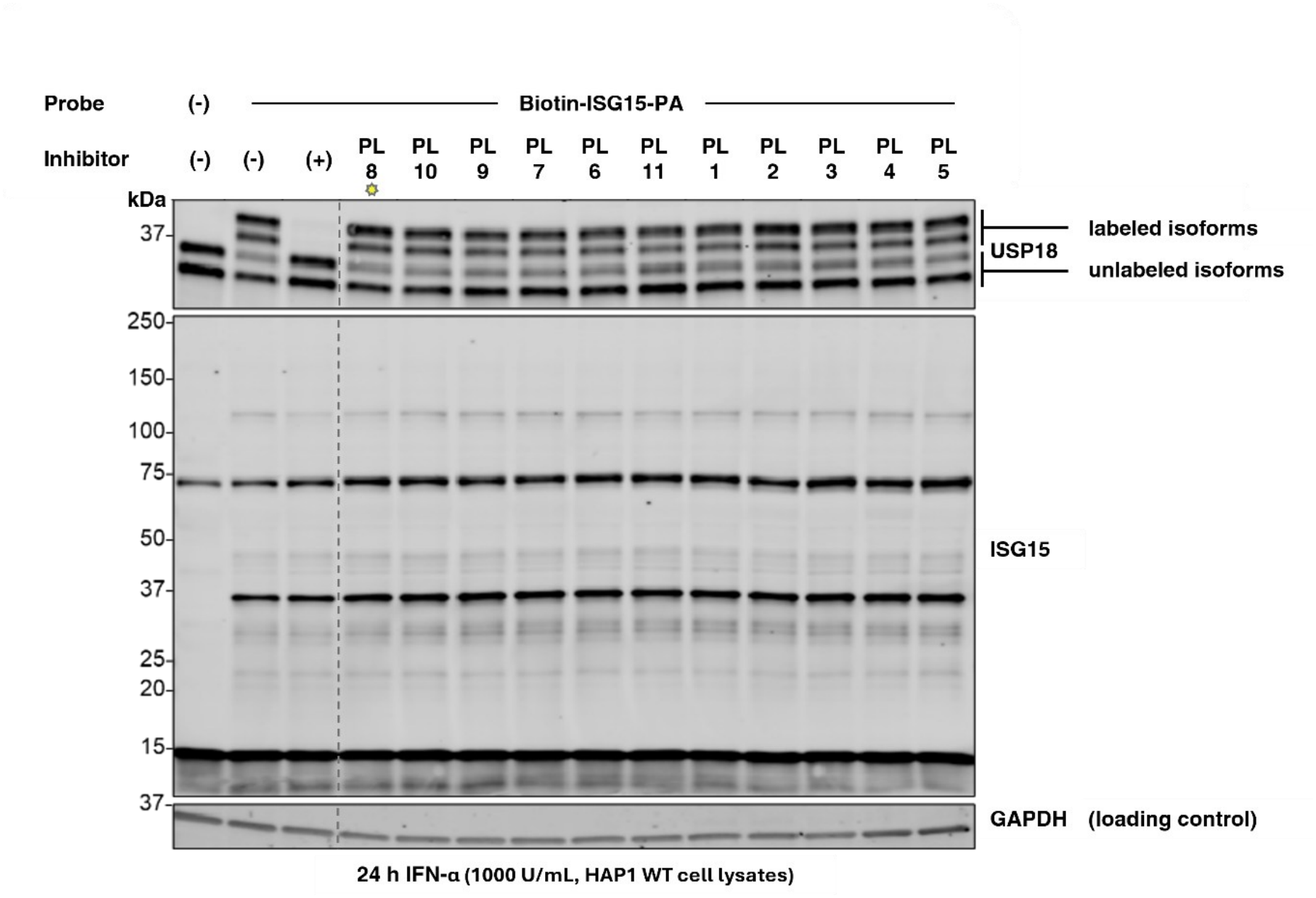
Selectivity profiling of PL^pro^-binding peptides **PL1**–**PL11** against USP18 and human reactive deISGylating enzymes. HAP1 cells were treated with IFN-α2 (1,000 U mL^−1^) for 24 h to induce USP18 expression. Following cell lysis, lysates were incubated with **PL1**–**PL11** (20 μM, 1 h) and subsequently with biotin-ISG15-PA for 45 min. Probe labeling of USP18 (top gel) was analyzed by SDS-PAGE followed by immunoblotting with an anti-USP18 antibody. Labeling of other ISG15-PA-reactive deISGylating enzymes (middle gel) was analyzed analogously using an anti-ISG15 antibody. No-probe and USP18-inhibitor-treated samples were included as negative and positive competition controls, respectively (left of the dashed line). Probe-labeled and unlabeled USP18 species are indicated. (−) = not present; (+) = positive control inhibitor.

### Modeling studies on possible PL^pro^ binding modes of PL8

To explore how **PL8** interacts with PL^pro^ and to develop a hypothesis for its inhibitory activity, we computationally investigated possible binding modes. As **PL8** lacks obvious substrate-mimetic features such as the double glycine motif present in nsp3,^[22]^ its likely binding mode could not be readily predicted from its sequence. Hence, following experimental characterization of **PL8**, its possible modes of interaction with PL^pro^ were computationally investigated. Recently, the docking software GNINA has been applied to help mapping potential binding modes of a macrocyclic peptide identified by phage display.^[73]^ On this basis, an energy-minimized model of **PL8** based on a reported X-ray crystal structure of SARS-CoV-2 PL^pro^ was subjected to whole-protein blind docking using GNINA (**Figure 4**).^[35, 74]^

**Figure 4.**
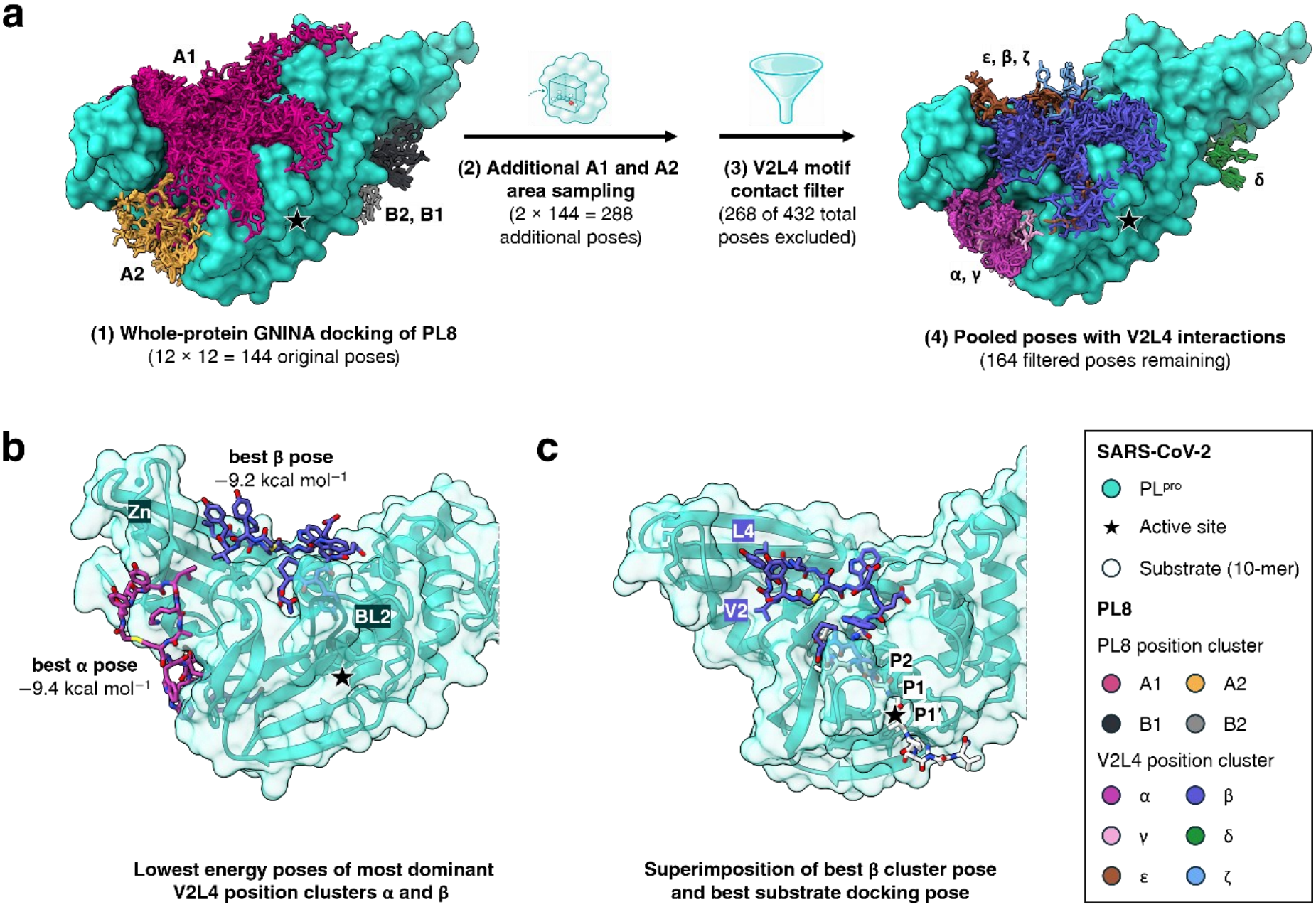
Modeling of **PL8** binding to SARS-CoV-2 PL^pro^ (PDB: 7CJM)^[35]^ visualized using ChimeraX.^[78]^ (a) Whole-protein GNINA docking of **PL8** to PL^pro^ revealing four subclusters sorted by ligand position. Additional focused docking and subsequent filtering for poses in which both residues of the V2L4 motif contact the PL^pro^ surface within 4 Å revealed six clusters by V2L4 position. (b) Lowest energy poses of the two dominant V2L4 clusters (α / β), indicating proximity of the lowest energy β pose to secondary structure element BL2. (c) Superimposition of the lowest energy β pose with the top ranked docking pose of a pp1a/1ab-derived 10-mer substrate peptide comprising the nsp2↓nsp3 cleavage site labeled using Schechter-Berger nomenclature.^[79]^

Twelve independent whole-protein docking runs, each initiated with a different random seed, yielded 144 binding poses. Across the generated orientations, both the cyclic and acyclic components of **PL8** are positioned to make extensive contacts with the PL^pro^ surface. To identify recurring binding sites, the docked poses were structurally grouped according to the position and conformation of **PL8**, revealing four subclusters (**Figure 4a**). Notably, the dominant A1 cluster covers the extended PL^pro^ surface that is involved in ISG15 and ubiquitin recognition.^[29, 75]^ As A1 (78%) and A2 (14%) accounted for the vast majority of the original poses, the corresponding binding areas were subjected to focused docking, generating an additional 144 poses for each.

Given the importance of V2 and L4 for inhibition of **PL8** as determined by the Ala-scanning results (**Figure 2b**), the combined docking data were filtered for poses in which these residues approached the protein surface within 4 Å, a distance compatible with hydrogen bonding and van der Waals interactions.^[76]^ This cut-off retained 38% of all poses, which were further clustered according to the position of the V2L4 motif, revealing six recurrent orientations α–ζ (**Figure 4a**). The two most populated groups, the α-(70%) and β-(19%) clusters, contained poses with predicted binding energies as low as −9.4 kcal mol^−1^ and −9.2 kcal mol^−1^, so the energy ranking does not meaningfully differentiate the two clusters (**Figure 4b**).

The α-cluster originated from the A2 region, which also yielded a higher proportion of V2L4-contacting poses in the original whole-protein docking. This region, however, is located relatively far from the catalytic triad. By contrast, the β-cluster occupied the extended protein recognition surface that was also covered by the A1 cluster, positioning **PL8** close to the active-site entrance, with its tail part reaching BL2 in the vicinity of the S3/S4 sites (**Figure 4b**).^[21, 35, 77]^ In a separate docking experiment, a pp1a/1ab-derived 10-mer peptide comprising five residues either side of the nsp2↓nsp3 cleavage site was used as a reduced model of the peptide substrates of the SPE-MS activity assays. The majority of its adopted poses (63%) clustered within the canonical substrate-binding region, extending through to the catalytic center (**Figure S6**). These substrate poses coincide closely with the β-cluster, as every β–substrate cluster pose pair appears to share van der Waals volume. Superimposition with the lowest-energy β-pose implied spatial overlap at the active-site entrance near BL2, especially through the **PL8** tail residues W11, Y12 and P13 (**Figure 4c**). Therefore, the β-cluster provides an attractive working model for how **PL8** might restrict productive substrate access to the active site.

## Discussion and Conclusions

This study successfully employed RaPID selection for the *de novo* discovery of potent macrocyclic peptide inhibitors of SARS-CoV-2 PL^pro^, a protease target characterized by an extended and conformationally dynamic substrate-recognition surface. **PL8** was clearly distinguished from the other selected cyclic peptides (**Figure 1**), both by its lariat structure and sub-micromolar potency, motivating further investigation on it.

Formation of an enlarged macrocycle **PL8**-**CYC(1**–**14)** ablated detectable binding and inhibition, while the isolated cyclic region **PL8**-**DEL(8**–**14)** and linear tail **PL8**-**DEL(1**–**7)** showed no PL^pro^ inhibitory activity. Alanine scanning identified that residues important for inhibition are present throughout both the macrocycle and tail, with substitution of the V2L4 motif within the ring ablating inhibition (**Figure 2**). The activity of **PL8** therefore appears to depend on both its original residue composition and an intact lariat structure. The sensitivity of PL^pro^ inhibition to the presence of V2 and L4 provided an experimentally informed feature that guided modeling of possible binding modes.

Importantly, the PL^pro^-binding macrocycles **PL1**–**PL11** showed no detectable inhibition of USP18 at micromolar concentrations, in the case of **PL8** >50-fold above its IC_50_ against PL^pro^ (**Figure 3**). This is evidence for the likely selective inhibition of viral PL^pro^ by **PL8** over the main human deISGylating enzyme USP18 and ISG15-PA-reactive enzymes. Broader off-target profiling, including against deubiquitinases, will further define the extent of **PL8** selectivity.

Computational docking provided potential explanations for how **PL8** might interact with PL^pro^: One of the dominant orientation clusters (β) positioned **PL8** close to the substrate entrance near BL2, a feature that is often targeted by small molecule PL^pro^ inhibitors, including GRL0617.^[23–28]^ Superimposition with a reduced 10-mer substrate peptide revealed spatial overlap with the predicted binding poses of the β cluster (**Figure 4c**), suggesting that **PL8** might inhibit PL^pro^ by restricting productive substrate access to the active site. While this model is unvalidated in the absence of an experimental structure of the PL^pro^–**PL8** complex, it provides a plausible framework for interpreting the inhibition data (**Figures 1** and **2**) and could enable medicinal chemistry optimization by possibly rigidifying the V2L4-presenting ring and optimizing the interactions of the tail with BL2.

The lariat topology of **PL8** places it amongst a growing set of successful RaPID-derived lariats. In a selection against methionine adenosyl transferase 2A (MAT2A), a lariat species emerged during affinity maturation and was approximately an order of magnitude more potent than the original monocyclic hit.^[49]^ Reverting the sequence to obtain the corresponding full-length cycle reduced inhibitory potency by one order of magnitude.^[49]^ In studies targeting the cofactor-independent phosphoglycerate mutases, co-crystal structures of lariat peptides show contacts to the target protein from both the macrocycle and the tail.^[80–82]^ Tail shortening or substitution reduced inhibition, and tail removal inactivated the macrocycle.^[80, 82]^ The same requirement for the cyclic and exocyclic parts together was shown in our studies with lariat **PL8**, highlighting the functional importance of this architecture. A specialized RaPID library design has been introduced to suppress lariat formation, which is often not intended by the original library design.^[83]^ In selected cases, as demonstrated by the examples above, however, the lariat topology becomes an asset rather than an undesirable by-product.

**PL8** is a starting point for *in vivo* active PL^pro^ inhibitor development, supported by the initial structure-activity relationships established here. Intensive medicinal chemistry campaigns have previously transformed mRNA display-derived macrocycles into highly optimized FDA-approved drugs.^[84–86]^ Our findings indicate that display-derived macrocyclic peptides enable inhibition of PL^pro^ and potentially restrict access to its narrow substrate entrance, establishing a basis for future medicinal chemistry optimization for *in vivo* inhibition.

## Experimental Details

### Recombinant SARS-CoV-2 PL^pro^ expression

Expression plasmids encoding for Avi-tagged SARS-CoV-2 PL^pro^ were assembled using In-Fusion cloning.^[87]^ *In vivo* biotinylated Avi-tagged SARS-CoV-2 PL^pro^ constructs (**Table S1**) were produced recombinantly in *Escherichia coli* with co-expressed BirA and purified by affinity chromatography.^[54, 88]^ Further details are provided in the Supporting Information. Wild-type SARS-CoV-2 PL^pro^ was recombinantly expressed and purified as described.^[65]^

### RaPID mRNA display selection

RaPID selection was performed with minor modifications to established procedures,^[61, 89]^ using semi-randomized libraries comprising 8–15 NNK codons followed by a cysteine codon for cyclization (**Table S2**), with either D- or L-configured *N*-chloroacetyl-tyrosine as the reprogrammed initiator residue. The mRNA libraries were ligated to a puromycin linker using T4 ligase and translated by the reprogrammed flexible *in vitro* translation (FIT) system at 37 °C for 30 min using reaction volumes of 50 μL in the first round and 5 μL in subsequent rounds. The mixtures were incubated at 25 °C for 12 min to allow formation of peptide–mRNA conjugates and to promote spontaneous thioether cyclization. Following ribosome dissociation induced by addition of EDTA, reverse transcription was performed (42 °C for 60 min) using RNase H-deficient M-MLV reverse transcriptase. From the second round onward, the resulting peptide–mRNA:cDNA conjugates were subjected to three sequential negative selections against plain Dynabeads M280 streptavidin before incubation with those bound to biotinylated PL^pro^ at 4 °C for 15 min. After three washes with ice-cold Tris-buffer (50 mM Tris-HCl, pH 8.0, 300 mM NaCl, 0.5 mM TCEP), bead-bound cDNA was eluted at 95 °C for 5 min, quantified by real-time PCR, and amplified for the subsequent selection round. Following a marked increase in the positive-to-negative selection recovery ratio (**Figure S2**), cDNA recovered from the respective selection rounds was amplified with indexed primers and subjected to next-generation sequencing on an Illumina MiSeq platform (**Figure S3**).

### Peptide synthesis and purification

Peptides were synthesized on a 25 μmol scale by automated Fmoc solid-phase peptide synthesis on Rink amide resin as described for related peptides.^[49]^ For sequences requiring cyclization, following N-terminal chloroacetylation, cleavage, global deprotection and intramolecular thioether formation was accomplished before purification by reverse-phase HPLC. Peptide identity and purity were confirmed by MALDI-TOF mass spectrometry and LC–MS (**Figure S4**).

### Surface plasmon resonance assays

Peptide binding to SARS-CoV-2 PL^pro^ was measured by SPR using a Biacore 8K at 25 °C using His_6_/Avi-tagged biotinylated PL^pro^ immobilized on a CAP sensor chip similarly to reported procedures.^[49]^ Peptide dilution series were analyzed by single-cycle kinetics (one series per peptide) at 30 μL min⁻¹ in Tris-buffer (50 mM Tris-HCl, pH 8.0, 300 mM NaCl, 0.5 mM TCEP, 0.1% DMSO). Sensorgrams were fitted to a 1:1 interaction model using Biacore Evaluation Software (**Figure S5**).

### Mass spectrometry-based inhibition assay

SARS-CoV-2 PL^pro^ *in vitro* inhibition assays to determine IC_50_ values (**Table S3**) for purified recombinant PL^pro^ were performed using solid-phase extraction mass spectrometry (SPE-MS) using a RapidFire 365 coupled to an Agilent 6550 Q-TOF machine and IRF3-ISG15-derived branched peptide, and in selected cases, with a pp1a/1ab nsp2↓nsp3-derived linear 20-mer peptide (**Table S4**) following reported procedures.^[32, 64–66]^ IC_50_ values are means ± standard deviation of three independent experiments (n = 3).

### Computational docking

Docking of **PL8** to SARS-CoV-2 PL^pro^ was performed with GNINA 1.3.2 using a rigid receptor (PDB: 7CJM)^[35]^ and flexible ligand on NVIDIA GPU-accelerated cloud instances using custom Python code (**Code S1**).^[74]^ MMFF94-minimized models of **PL8** or viral decapeptide substrate (**Table S4**) generated using Open Babel 3.2^[90]^ were subjected to independent docking runs with random seeds. An exhaustiveness of 128 was set for each run, with 12 independent runs performed per ligand and 12 poses retained from each run. Following the whole-protein docking of **PL8**, binding poses were clustered by ligand orientation (**Code S2**). The two dominant interaction regions were subjected to focused docking (**Code S1**). Docking boxes were defined from the five lowest-energy poses of each cluster and extended by 4 Å in each dimension. Resulting poses were clustered according to the overall position and conformation of the ligand or following V2 and L4 contact filtering within 4 Å of the protease surface according to the position of the V2L4 motif (**Code S2**). Docked complexes (**Data S1**, **Table S5–S7**, **Figure 4, Figure S6**) were inspected using UCSF ChimeraX 1.10.^[78]^

### Human USP18 and ISG15-PA-reactive occupancy assays

Human USP18 and ISG15-PA-reactive deISGylating enzyme cross-reactivity was assessed according to reported procedures^[69–70]^ by competitive activity-based protein profiling in lysates of HAP1 wild-type cells previously stimulated with IFN-α2 (1,000 U mL^−1^, 24 h). Lysates (75 μg total protein in a 40 μL reaction volume) were preincubated with **PL1–PL11** (20 μM, 1 h), then incubated with a biotin-ISG15-PA (∼10 kDa; containing the C-terminal ubiquitin-like domain, residues 79–156) activity-based probe for 45 min at 37 °C in the presence of macrocyclic peptides. Reactions were quenched with Laemmli sample buffer supplemented with DTT, boiled, then resolved by SDS-PAGE. Probe labeling was assessed by immunoblotting for USP18 using an anti-USP18 antibody (D4E7; Cell Signaling Technology, #4813) and for ISG15 using an anti-ISG15 antibody (F-9; Santa Cruz Biotechnology, #sc-166755). GAPDH was used as a loading control (Cell Signaling Technology, #97166). No-probe and USP18-inhibitor-treated samples were included as negative and positive competition controls, respectively.

## Supporting information

Supporting Information (incl. Tables)

## Acknowledgments

HS thanks the Japan Society for the Promotion of Science (JSPS) through a Grant-in-Aid for Specially Promoted Research (JP20H05618) and from the Japan Science and Technology Agency (JST) through the Adopting Sustainable Partnerships for Innovative Research Ecosystem (ASPIRE, JPMJAP24B3). The APF lab was supported by the Chinese Academy of Medical Sciences Innovation Fund for Medical Science, China (2018-I2M-2-002, 2024-I2M-2-001-1). TAC was supported by a joint U. Oxford and Diamond Light source BBSRC studentship. MS acknowledges the JSPS for a Grant-in Aid for Scientific Research (Kakenhi, 25KJ1001). HA acknowledges support by the MEXT Supporting Pioneering Research through AI for 1,000 Discovery Challenges Program (SPReAD) Japan (JPMXP1726261523). SU is grateful to the Alexander von Humboldt Foundation for a Feodor Lynen Research Fellowship.

## Note

The authors declare no competing interests.

