## Supporting Information (incl. Tables) for "A Potent Lariat Peptide that Selectively Inhibits the SARS–CoV–2 Papain-Like Protease": Supporting-Information.pdf

* *Correspondence to: christopher.schofield@chem.ox.ac.uk; hsuga@chem.s.u-tokyo.ac.jp*

### *Abbreviations*

| | |
|---|---|
| BEH | ethylene bridged hybrid |
| ESI | electrospray ionization |
| GAPDH | glyceraldehyde-3-phosphate dehydrogenase |
| GPU | graphics processing unit |
| $IC_{50}$ | half-maximal inhibitory concentration |
| ISG15 | interferon-stimulated gene 15 |
| $k_a$ | association constant |
| $k_d$ | dissociation constant |
| $K_D$ | equilibrium dissociation constant |
| LC | liquid chromatography |
| MALDI | matrix-assisted laser desorption/ionization |
| MS | mass spectrometry |
| MW | molecular weight |
| NNK | degenerate codon (N = A, C, G, T; K = G, T) |
| OPC | oligonucleotide purification cartridge |
| PCR | polymerase chain reaction |
| $PL^{pro}$ | papain-like protease |
| RaPID | random nonstandard peptides integrated discovery |
| RP-HPLC | reversed-phase high-performance liquid chromatography |
| SARS-CoV-2 | severe acute respiratory syndrome coronavirus 2 |
| SDS-PAGE | sodium dodecyl sulfate polyacrylamide gel electrophoresis |
| SPE | solid-phase extraction |
| SPR | surface plasmon resonance |
| TFA | trifluoroacetic acid |
| TOF | time-of-flight |
| UPLC | ultra-performance liquid chromatography |
| USP18 | ubiquitin specific protease 18 |
| UV/Vis | ultraviolet/visible |
| v/v | volume per volume |

#### *Materials*

Unless otherwise specified the materials used in this study were purchased from Nacalai Tesque, Fujifilm Wako, Tokyo Chemical Industry, Thermo Fisher Scientific, Eurofins Genomics, Integrated DNA Technologies, GenScript, Sigma Aldrich, Watanabe Chemical, Angene or BLD Pharmatech. Commercially obtained chemicals were used as received without further purification. Oligonucleotides were procured in OPC purification grade. Ultrapure water was produced in-house using a Milli-Q purification system (Millipore). RaPID selections were performed using Protein LoBind microcentrifuge tubes (Eppendorf).

#### *Instrumentation*

Recombinant proteins were purified using the ÄKTA pure chromatography system with a 5 mL HisTrap HP column (Cytiva). UV/Vis absorbance measurements were performed with a NanoDrop 2000c (Thermo Fisher). Real-time PCR was performed using a LightCycler 96 instrument (Roche). Next-generation sequencing was performed on a MiSeq instrument (Illumina). Sequencing data were analyzed using CLC Sequence Viewer (Qiagen). Peptides were made using a Syro I automated peptide synthesizer (Biotage) and purified by RP-HPLC using a Nexera X2 (Shimadzu) fitted with a Chromolith prep RP18 column (100 × 25 mm) using 0.1% (v/v) TFA in ultrapure water (solvent A) and 0.1% (v/v) TFA in acetonitrile (solvent B) as mobile phases. UPLC analysis was performed using a Nexera X2 system (Shimadzu) fitted with an Acquity UPLC BEH C18 column (300 Å, 1.7 µm, 2.1 × 150 mm; Waters) using the same mobile phases at a flow rate of 0.5 mL $min^{-1}$ and 60 °C. LC–MS analysis was performed using a Xevo G2-XS quadrupole-TOF mass spectrometer coupled to an Acquity UPLC I-Class system (Waters) fitted with an Acquity UPLC peptide BEH C18 column (2.1 × 150 mm), using 0.1% (v/v) formic acid in water (solvent A) and 0.1% (v/v) formic acid in acetonitrile (solvent B) at a flow rate of 0.3 mL $min^{-1}$ and 60 °C. MALDI-TOF mass spectrometry was performed using an ultrafleXtreme instrument (Bruker) in reflectron positive mode. Surface plasmon resonance (SPR) measurements were performed using a Biacore 8K instrument (GE Healthcare) with a CAP sensor chip. MS-based *in vitro* inhibition assays were performed using a RapidFire 365 high-throughput SPE system coupled to a 6550 Q-TOF mass spectrometer (Agilent Technologies). Computational studies were performed using cloud computing resources provided through Google Colab Pro+, RunPod or Vast.ai. Hardware configurations included NVIDIA GPUs (e.g., A100 PCIe, RTX 4090, RTX 3060 Ti) and AMD CPUs (e.g., EPYC 7763, EPYC 7B13, EPYC 9654).

##### *Protein expression and purification*

A SARS-CoV-2 $PL^{pro}$ construct containing an N-terminal Avi-tag encoded on pOPINF was transformed into *Escherichia coli* BL21(DE3)-pRARE-2-pCDF-BirA. Cells were cultured in autoinduction TB medium (Formedium), supplemented with 10 mM biotin and incubated for 6 h at 37 °C, followed by 10 h at 18 °C. The cells were lysed by sonication, clarified by centrifugation and the *in vivo* biotinylated protein was purified using Streptavidin Mutein Matrix (Roche), with a two-step elution of 10 mM and then 50 mM biotin. The protein was further purified and buffer-exchanged by size exclusion chromatography on an S200 16/600 pg column (Cytiva) using 50 mM Tris, pH 8.0, 300 mM NaCl. The protein was stored at −80 °C prior to its use in the RaPID selection.

$His_6$/Avi-tagged SARS-CoV-2 $PL^{pro}$ was produced in *E. coli* BL21 Gold (DE3) using a modified pQE-80L vector co-encoding BirA and $PL^{pro}$. Cells were cultured in ampicillin-supplemented LB medium containing 50 μM biotin and 5 μM $ZnCl_2$, induced at an $OD_{600}$ of ~0.6 with 0.1 mM IPTG, and incubated for 16 h at 37 °C. Following cell lysis by sonication and after clarification by centrifugation, the recombinant protease was purified by Ni(II)-affinity chromatography, desalted into Tris-buffered saline (pH 8.0) containing 10% glycerol and 0.5 mM TCEP-HCl, and concentrated by ultrafiltration. Protein concentrations were determined by absorbance at 280 nm, and aliquots were stored at −80 °C before their use for SPR.

The amino acid sequences of recombinantly expressed SARS-CoV-2 $PL^{pro}$ constructs are in a separate Excel sheet (**Table S1**).

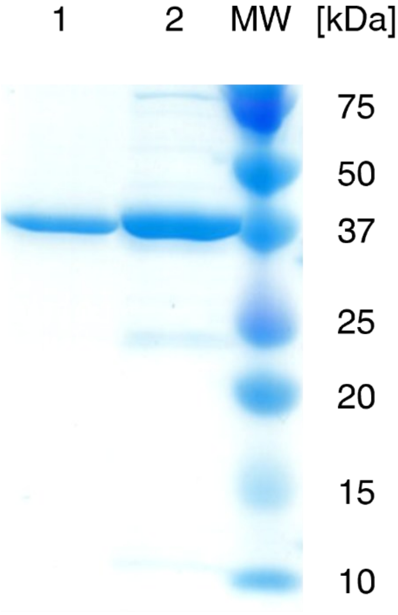

**Figure S1.** Cropped Coomassie-stained SDS-PAGE analysis of *in vivo* biotinylated SARS-CoV-2 $PL^{pro}$ (1: Avi-tag, 2: $His_6$-tag, Avi-tag) with molecular weight marker (MW; Bio-Rad, #1610374). The uncropped gel is shown in Figure S7.

*RaPID selection*

DNA sequences of the RaPID libraries are in a separate Excel sheet (**Table S2**).

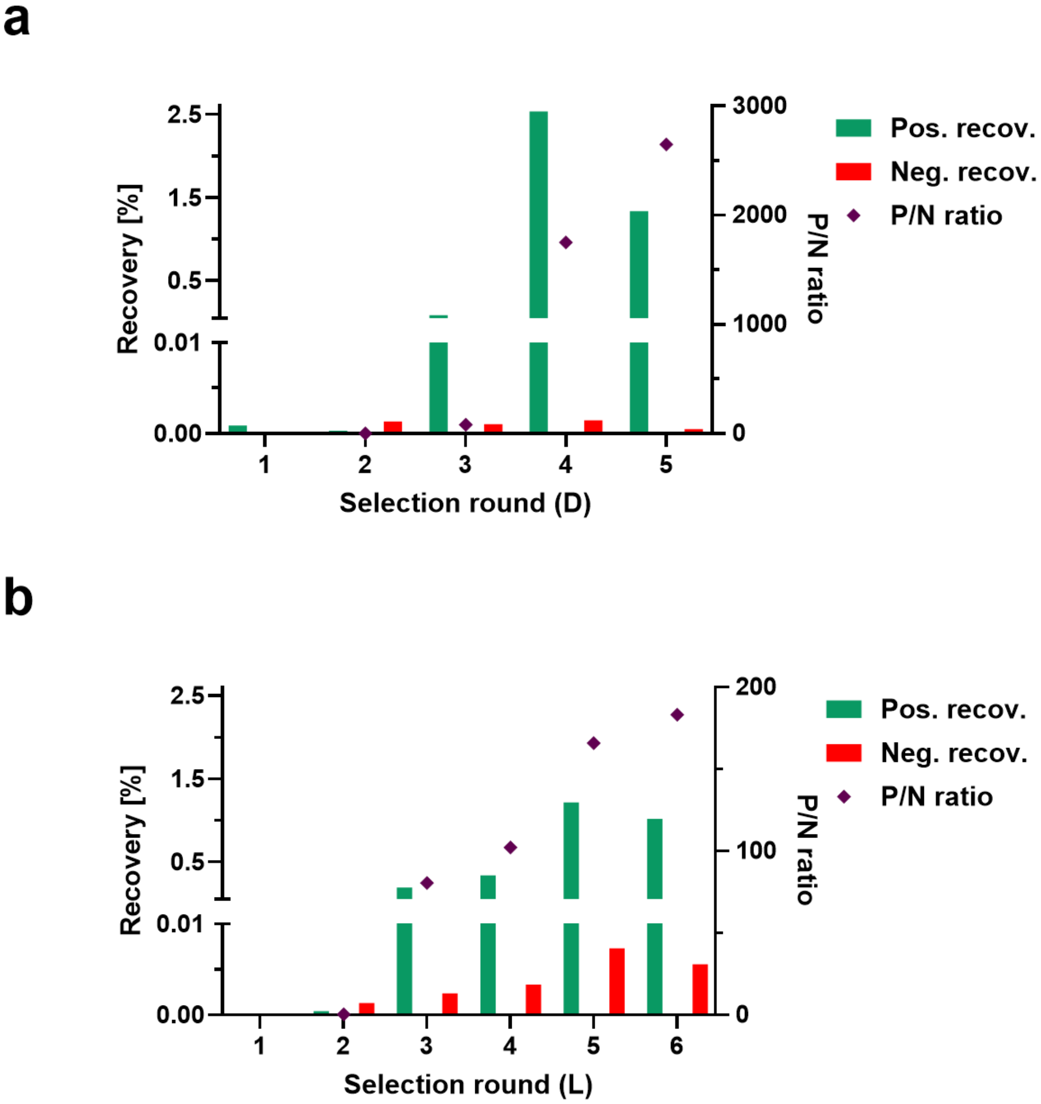

**Figure S2.** Progress of the RaPID selection of (a) D-Tyr and (b) L-Tyr NNK libraries against immobilized $PL^{pro}$. Positive recovery (green), negative recovery (red), and the corresponding positive-to-negative (P/N) ratio (purple) are shown.

**a** D-Tyr, round 4

| | | | |
|---|---|---|---|
| | 07.57% | M I V C R - - - Y R L W S G - W H - - S - C | 15 aa |
| | 02.89% | M S V C R - - - W R L W S G - W T A L S - C | 17 aa |
| | 00.37% | M V T C R - - - Y R L W S G - W - - - - - C | 13 aa |
| | 00.29% | M R T C R - - - Y R L W N S - W P N N Y - C | 17 aa |
| | 00.22% | M R N C R - - - Y R L W L G Q W P - - S - C | 16 aa |
| | 00.81% | M R T C R - - - W R L W N A - W P - Y E - C | 16 aa |
| | 00.24% | M T L C R - - - W R L W S - C W - - - D - C | 14 aa |
| | 00.25% | M L T C R - - - F R L W N G - W E - - N - C | 15 aa |
| | 00.41% | M R T C R - - - Y R V W - A H W P V S S - C | 17 aa |
| | 00.19% | M K T C R - - - L R - - - S G W S L F E T C | 16 aa |
| | 00.28% | M T S C R - - - L R - - - A G W S L F - - C | 14 aa |
| | 00.13% | M A C C R - - - L R - - - S G W D I - S R C | 15 aa |
| | 01.84% | M Y L Q R - - - W S K D A S V Y - - - - - C | 14 aa |
| | 00.99% | M Y L R S - - - W S K D P T V Y - - - - - C | 14 aa |
| | 00.93% | M Y L R L - - - I S K D E S V Y - - - - - C | 14 aa |
| | 00.74% | M Y L R L - - - Y T R D V S V Y - - - - - C | 14 aa |
| | 00.12% | M Y L Q R - - - I T R D D S V Y - - - - - C | 14 aa |
| PL 2 | 07.30% | M Y L R L - - - W S N D D T I Y - - - - - C | 14 aa |
| | 01.86% | M Y L Q R - - - Y S N D K S I Y - - - - - C | 14 aa |
| | 01.61% | M Y L R Q - - - I T R D S T I Y - - - - - C | 14 aa |
| | 00.24% | M Y L R Q - - - Y T Q D D S I Y - - - - - C | 14 aa |
| | 00.43% | M Y L R Q - - - L T K D K S V Y - - - - - C | 14 aa |
| | 00.11% | M F L R L - - - Y T S D L S V Y - - - - - C | 14 aa |
| | 02.18% | M N D I L - - - T A R T W K V Y R L - - N C | 17 aa |
| | 00.65% | M W I - R - - - Y R R W T T - - - - - H G C | 13 aa |
| PL 1 | 12.01% | M S T H W - - - R Y W D K T - H H F - - S C | 16 aa |
| | 00.18% | M S T H W - - - R Y W D K T - Y H F - - S C | 16 aa |
| | 00.15% | M S A H W - - - R Y W D K T - H H F - - S C | 16 aa |
| | 01.17% | M T S T W - - - R Y N E R N A F L F - - S C | 17 aa |
| | 03.98% | M T T S F - - - P - W D T P K H Y F - - S C | 16 aa |

**Figure S3.** Next-generation sequencing analysis of enriched sequences grouped by similarity. (a) D-Tyr library after round 4, (b) L-Tyr library after round 5 of selection against immobilized $PL^{pro}$. Sequences chosen as the basis for peptides **PL1–PL11** are labeled. *(continued, 1 of 5)*

**D-Tyr, round 4**

| | | | |
|---|---|---|---|
| | 00.94% | M S N S W - - - R Y W E I H - L R F - - T C | 16 aa |
| | 00.22% | M S N H W - - - R Y W R K Q - Y L F - - R C | 16 aa |
| | 00.64% | M T T S F - - - R Y W I K - K H W F - - P C | 16 aa |
| | 00.34% | M S T C - - - - D Y R L K H G W P I - - - C | 15 aa |
| | 01.29% | M T I T - - - - R Y A T K Y - W R R - - I C | 15 aa |
| | 00.50% | M I I T - - - - R Y A T S T - W R R - - I C | 15 aa |
| | 00.21% | M T I T - - - - K Y A T H W - Y H A - - I C | 15 aa |
| | 00.10% | M Q I T - - - - R Y A T K H - W K V - - V C | 15 aa |
| | 00.54% | M R I C R - - - L R W G W Q L - - - - - - C | 13 aa |
| | 00.18% | M C V C R - - - L R W G W K L L - - D P G C | 17 aa |
| | 00.11% | M A I C R - - - I R W G W S L T - - - - - C | 14 aa |
| | 00.16% | M L T C N - - - Y R L K G G - - - - W - D C | 14 aa |
| | 00.13% | M A L - - - - - - P W P L Y L G R Y R L Y C | 16 aa |
| | 00.27% | M L S R L - - - A R L A P N Q - - - N I Y C | 16 aa |
| | 00.13% | M L S A L - - - F I L A P G L - - - G I Y C | 16 aa |
| | 00.22% | M - - - - - - - W D V F G S T Y L R V K L C | 15 aa |
| | 00.13% | M Y F H R - - - L T R G - - - Y V N N I Y C | 16 aa |
| PL 5 | 02.57% | M N L R F - - - P W Q K P A Y F R - - - - C | 15 aa |
| | 00.35% | M C T N F - - - P W E Q Q R L F H - - - - C | 15 aa |
| | 03.36% | M R I T R - - - L A S R F - - - - W R S I C | 15 aa |
| | 00.10% | M N I T R - - - M A T P H - - - - Y L S I C | 15 aa |
| | 00.17% | M R I T Q - - - L A T R H Y K Y - - - - I C | 15 aa |
| PL 3 | 04.12% | M W L Q K - - - H I G F T S - - E T R V F C | 17 aa |
| | 01.75% | M F L R E - - - - - - W S K - - D L T V F C | 14 aa |
| PL 4 | 02.91% | M A L P W - - - N V - - Y K - - H L N V Y C | 15 aa |
| | 00.17% | M A L P H - - - L V - - Y T - - V L N V F C | 15 aa |
| | 00.49% | M H N V Y - - - Y R V R S R L - - - - - - C | 13 aa |
| | 01.00% | M F P V K - - - H T R Y G R - - - - - F P C | 14 aa |
| | 00.19% | M G S V L - - - Y A R T W R I Y N L T - - C | 17 aa |
| | 00.83% | M H R A R - - - D P C Y W Q R Y - - - - - C | 14 aa |

**Figure S3.** *(continued, 2 of 5)*

**D-Tyr, round 4**

| | | |
|---|---|---|
| 00.28% | M Y R S H - - - D L G A W Q R Y - - - - - C | 14 aa |
| 00.20% | M F L T F - - - K P R W F T A - - - - - - C | 13 aa |
| 01.07% | M A S C R - - - L R N G W P L - - N S L C C | 17 aa |
| 00.70% | M T G C R - - - L E R L E S R - - R S L - - | 15 aa |
| 00.12% | M F W P T - - - R S W N D W L - - - - R G C | 15 aa |
| 04.03% | M V R A K P W L W F L - - - - - - - - - - C | 12 aa |
| 00.16% | M S N - - - - - W F L S N Y H F W I R T R C | 17 aa |
| 00.47% | M A Y Y V C H V R R E L N K L - - - - - - C | 16 aa |
| 00.17% | M L S W N S Y P A A Y K D W - - - - - - F C | 16 aa |
| 00.17% | M V I S I L A H Y G E T P E - - - - - - Y C | 16 aa |
| 03.87% | M F I T V T A Y N G F V P S - - - - - - F C | 16 aa |
| 00.14% | M A V V H S I F G V H T - - - - - - L I G C | 16 aa |
| 00.10% | M Y G T R I - - - - - - - S S W I P Y L H C | 15 aa |

**Figure S3.** *(continued, 3 of 5)*

**b** **L-Tyr, round 5**

| | | | |
|---|---|---|---|
| PL10 | 03.98% | M L - - - - - R V Y S G D - P T I - - Y C | 13 aa |
| | 00.51% | M L - - - - - R A Y S G D - P T I - - Y C | 13 aa |
| | 00.34% | M L - - - - - R A W S N D - P T I - - Y C | 13 aa |
| PL11 | 02.57% | M L - - - - - R A Y S N D - P S I - - Y C | 13 aa |
| | 00.33% | M L - - - - - R V Y A S D - P S I - - Y C | 13 aa |
| | 00.24% | M L - - - - - R Y L A Q D - P S I - - Y C | 13 aa |
| | 02.40% | M L - - - - - R F L A K D - H T I - - Y C | 13 aa |
| | 00.44% | M L - - - - - R W L T R D - C T I - - Y C | 13 aa |
| | 00.30% | M L - - - - - R W L S Q D - P T V - - Y C | 13 aa |
| | 00.28% | M L - - - - - R Q Y S K D - W T I - - Y C | 13 aa |
| | 00.11% | M L - - - - - R A Y S S D - E T V - - Y C | 13 aa |
| | 00.47% | M L - - - - - R Y L T K D - Y T V - - Y C | 13 aa |
| | 08.99% | M L C A E S H R F W L S H F A S L - - - - | 17 aa |
| | 00.26% | M L C A E S H R F W S S H F A S L - - - - | 17 aa |
| | 01.11% | M - - - R Q Y P A L S R H F A H V - - W C | 16 aa |
| | 00.31% | M L A P A Y L R V W L V L R D A - - - - C | 17 aa |
| | 00.22% | M L D P T R N R F Y - - - - - - L - - Y C | 13 aa |
| PL 7 | 03.49% | M S A P S Y L R A Y L Q K R G - - - - L C | 17 aa |
| | 00.13% | M S A P P Y L R A Y L Q K R G - - - - L C | 17 aa |
| | 01.48% | M S A P S Y L R A Y L Q K R D - - - - L C | 17 aa |
| | 00.23% | M S A P P Y L R A Y L Q K R D - - - - L C | 17 aa |
| PL 6 | 03.55% | M S A P K R L R K Y L L R R G - - - - V C | 17 aa |
| | 00.10% | M S A P K R L R K Y L L Q R G - - - - V C | 17 aa |
| | 00.37% | M H I L S T L Q - - L L R I C - - - - P C | 15 aa |
| | 00.10% | M R E Y P Q A R E R L - R Q F - - - - L C | 16 aa |
| PL 8 | 05.70% | M V Y - L K A C W E E - - W Y - - - - P C | 14 aa |
| | 01.89% | M V Y - K K K C W E D - - W F G N - - T C | 16 aa |
| | 00.82% | M V Y - K P C A F Q E E S W Y V F - - - C | 17 aa |
| | 00.73% | M V Y - D R Y Q W Q - - A F I T D - - S C | 16 aa |
| | 00.31% | M I W - V Y L P W D - - - - - - - - - L C | 11 aa |

**Figure S3.** *(continued, 4 of 5)*

**L-Tyr, round 5**

| | | | |
|---|---|---|---|
| | 00.31% | M I W - V Y L P W D - - - - - - - - - A C | 11 aa |
| | 37.96% | M F L N R - - - - - - - P R W I P C P L C | 14 aa |
| | 00.17% | M F L N R - - - - - - - P Q W I P C P L C | 14 aa |
| | 00.11% | M L L N R - - - - - - - P R W I P C P L C | 14 aa |
| | 00.10% | M F L N R - - - - - - - P R W I P C P P C | 14 aa |
| | 00.23% | M F L N R - - - - - - - P R W V P C P L C | 14 aa |
| | 00.16% | M F L N R - - - - - - - P R W T P C P L C | 14 aa |
| | 00.10% | M F P N R - - - - - - - P R W I P C P L C | 14 aa |
| PL 9 | 01.28% | M A T R T N T V G K I L S S W V - - - - C | 17 aa |
| | 01.11% | M A T W T N T V G K I L S S W V - - - - C | 17 aa |
| | 00.65% | M A T K N N T V G L L L V R W I - - - - C | 17 aa |
| | 03.09% | M P C K I T R L - - - - - A W K - - - - C | 12 aa |
| | 00.98% | M P C R I T R L - - - - - A W T - - - - C | 12 aa |
| | 00.16% | M P C H I T R L - - - - - A W R W I D - C | 15 aa |
| | 00.11% | M H W R V R I T H Q P W K - - - - - S L C | 16 aa |
| | 00.41% | M Y - - - - - R Y L N S S L R E P C W P C | 16 aa |
| | 00.18% | M K L N - - - - - - - - T W G F P Y R Y C | 13 aa |
| | 00.56% | M H Y G - - - - - - - - - - W K V T L V C | 11 aa |
| | 00.10% | M E T R - - - - - I V V G R W R V V L V C | 16 aa |
| | 00.37% | M R R N N W - - - - - - - - - - - S I N C | 10 aa |
| | 00.14% | M R Y N N W - - - - - - - - - - - S I N C | 10 aa |
| | 00.21% | M L F L - - - - - - - - - F I G Y K L A C | 12 aa |
| | 00.10% | M A Q K S N - - - - T N G P F L V Y Y V C | 17 aa |
| | 00.10% | M I - - - - - G W T Q R H G Y Q L I H V C | 16 aa |

**Figure S3.** *(continued, 5 of 5)*

*Peptide characterization*

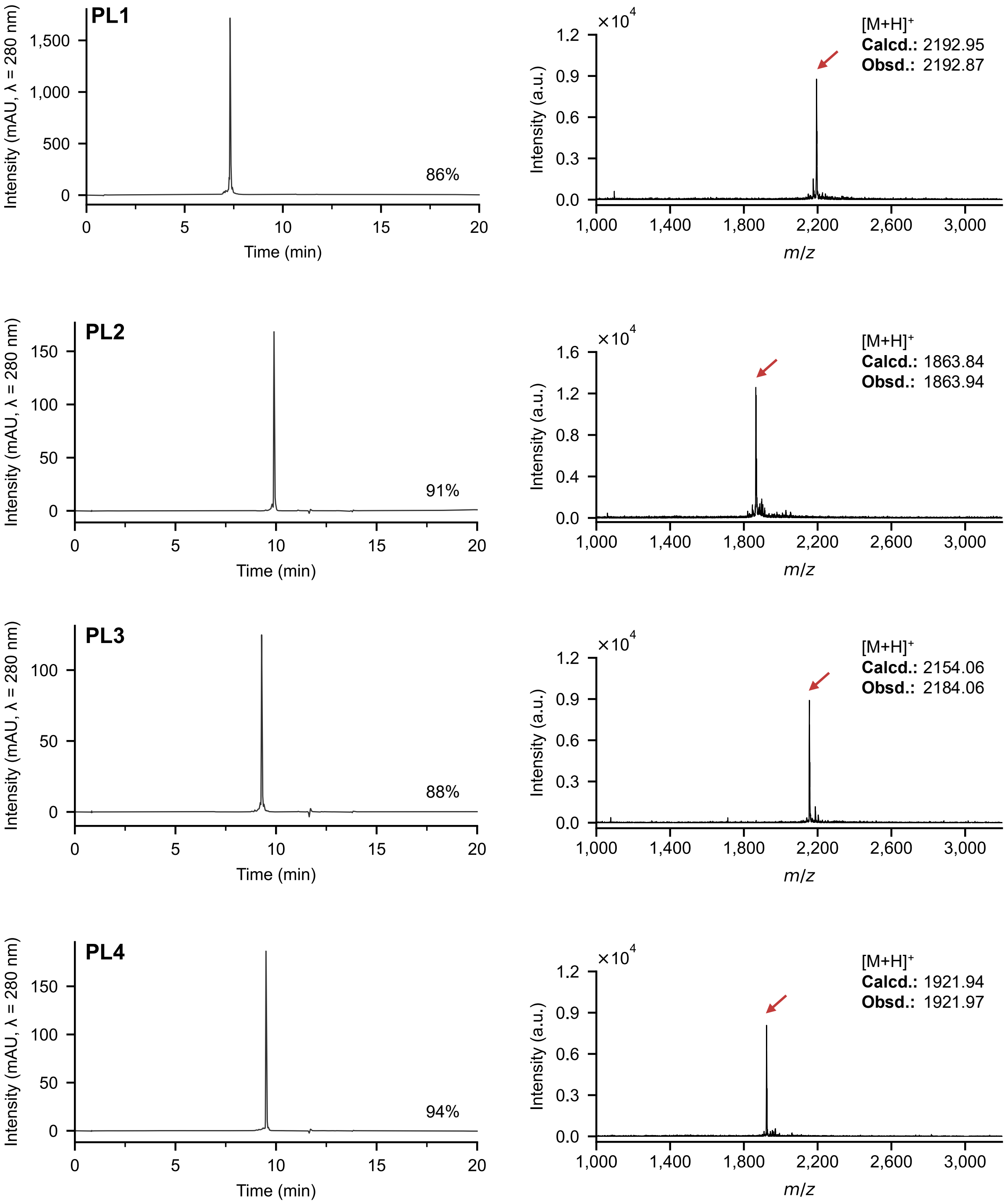

**Figure S4.** UPLC or LC-MS analysis of synthesized peptides, with identities confirmed by ESI-MS or MALDI-TOF-MS as indicated. Chromatographic traces show UV absorbance at 280 nm or ion-current intensity, as applicable. Arrows indicate the corresponding observed peptide masses. *(continued, 1 of 7)*

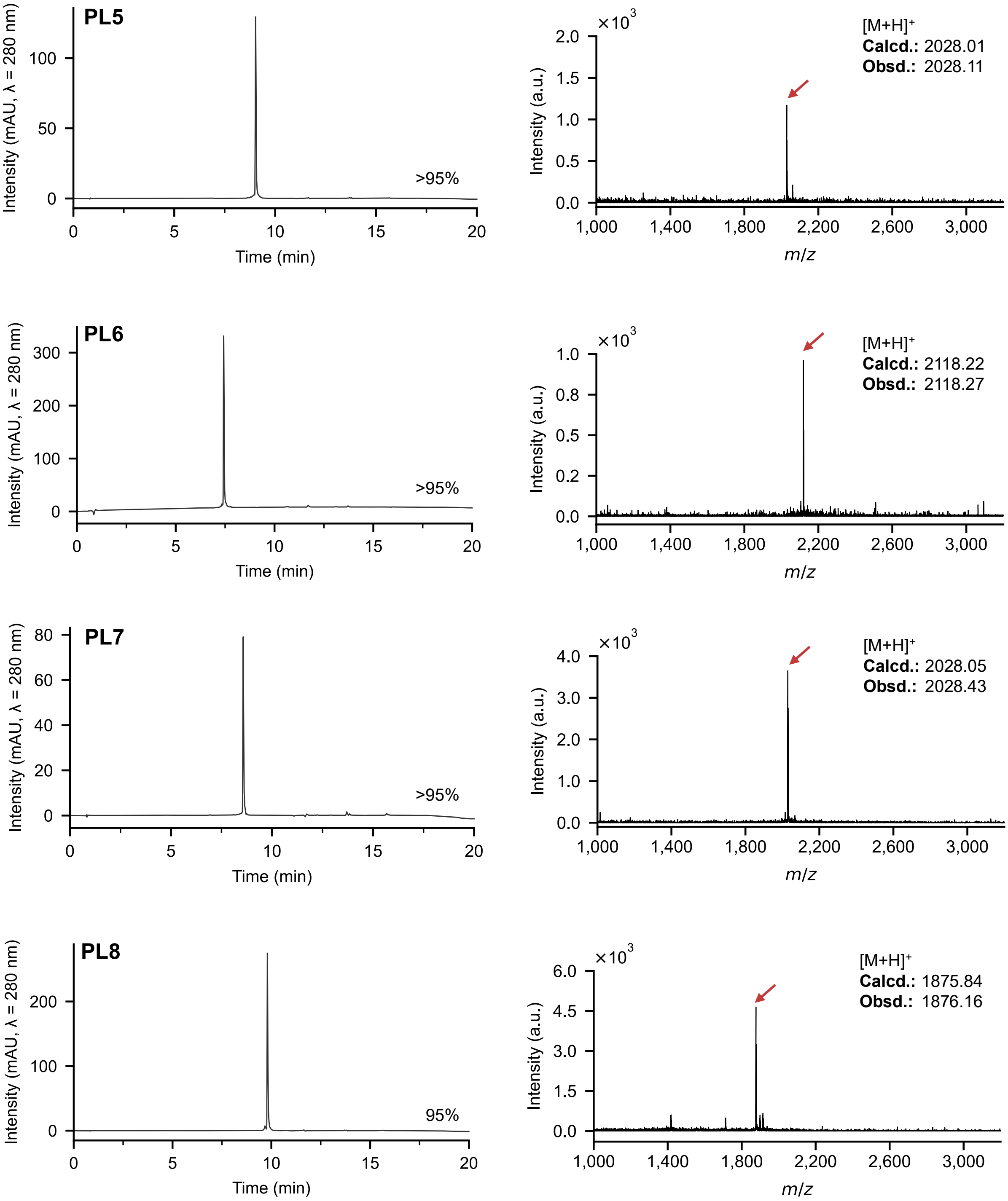

**Figure S4.** *(continued, 2 of 7)*

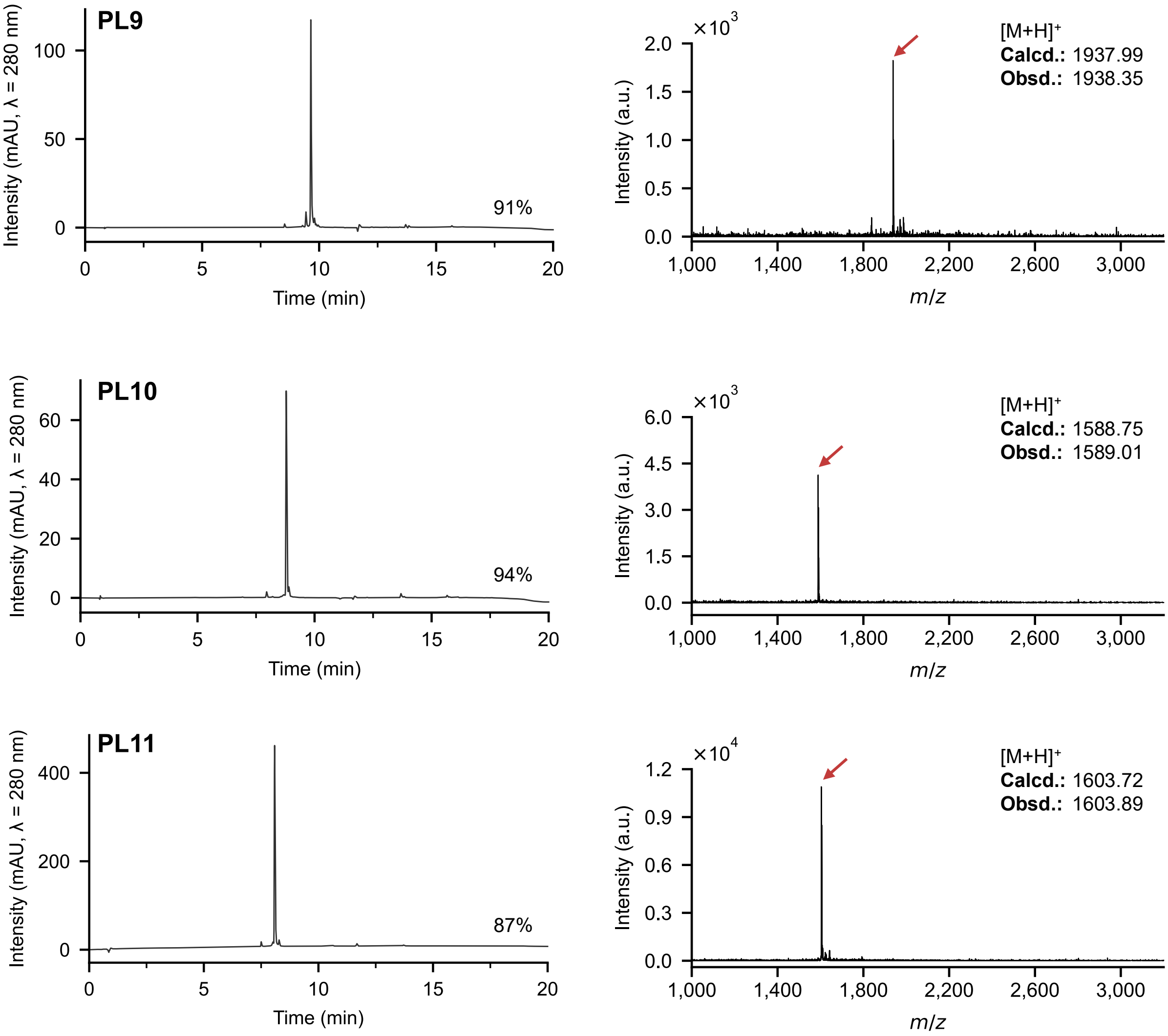

**Figure S4.** *(continued, 3 of 7)*

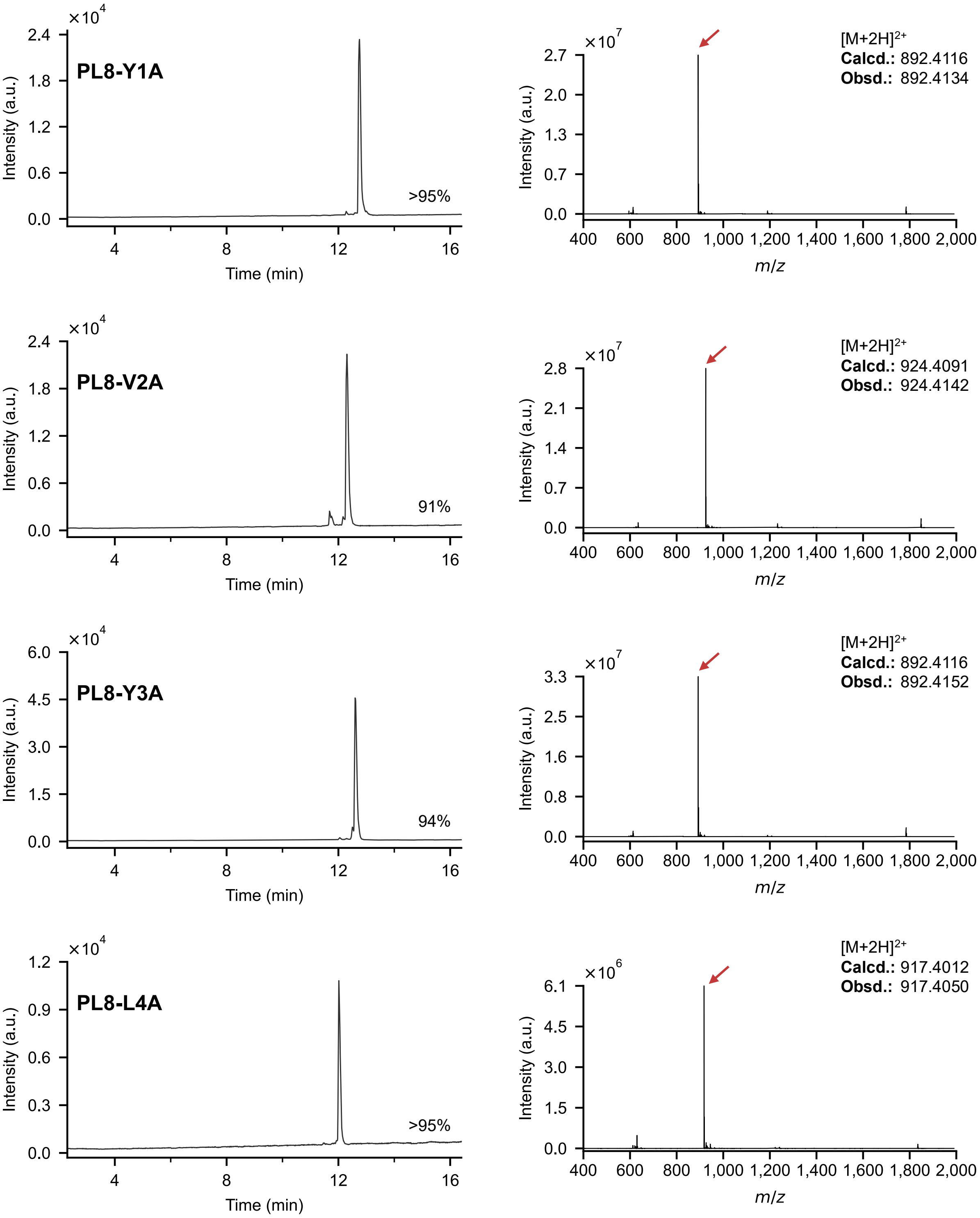

**Figure S4.** *(continued, 4 of 7)*

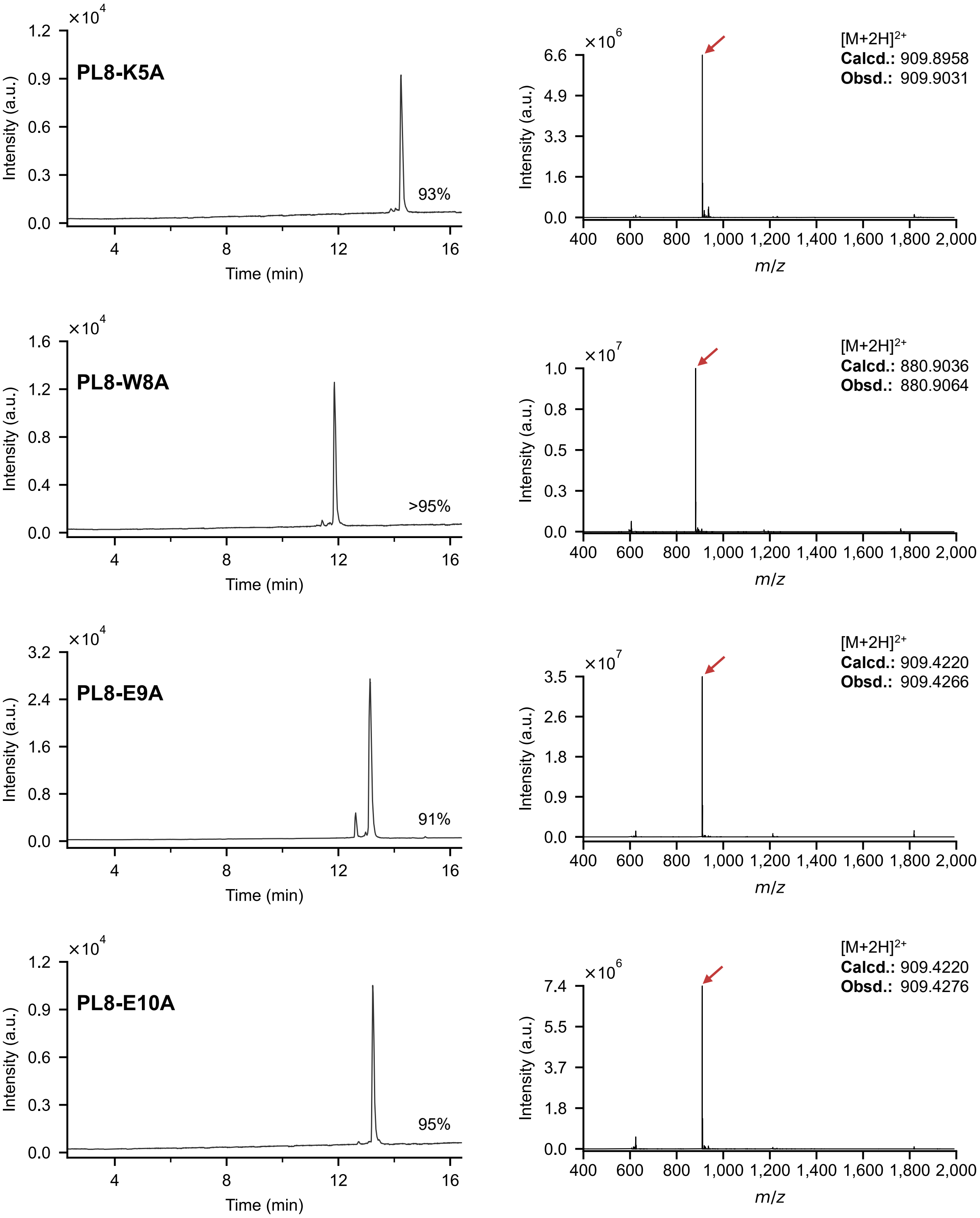

**Figure S4.** *(continued, 5 of 7)*

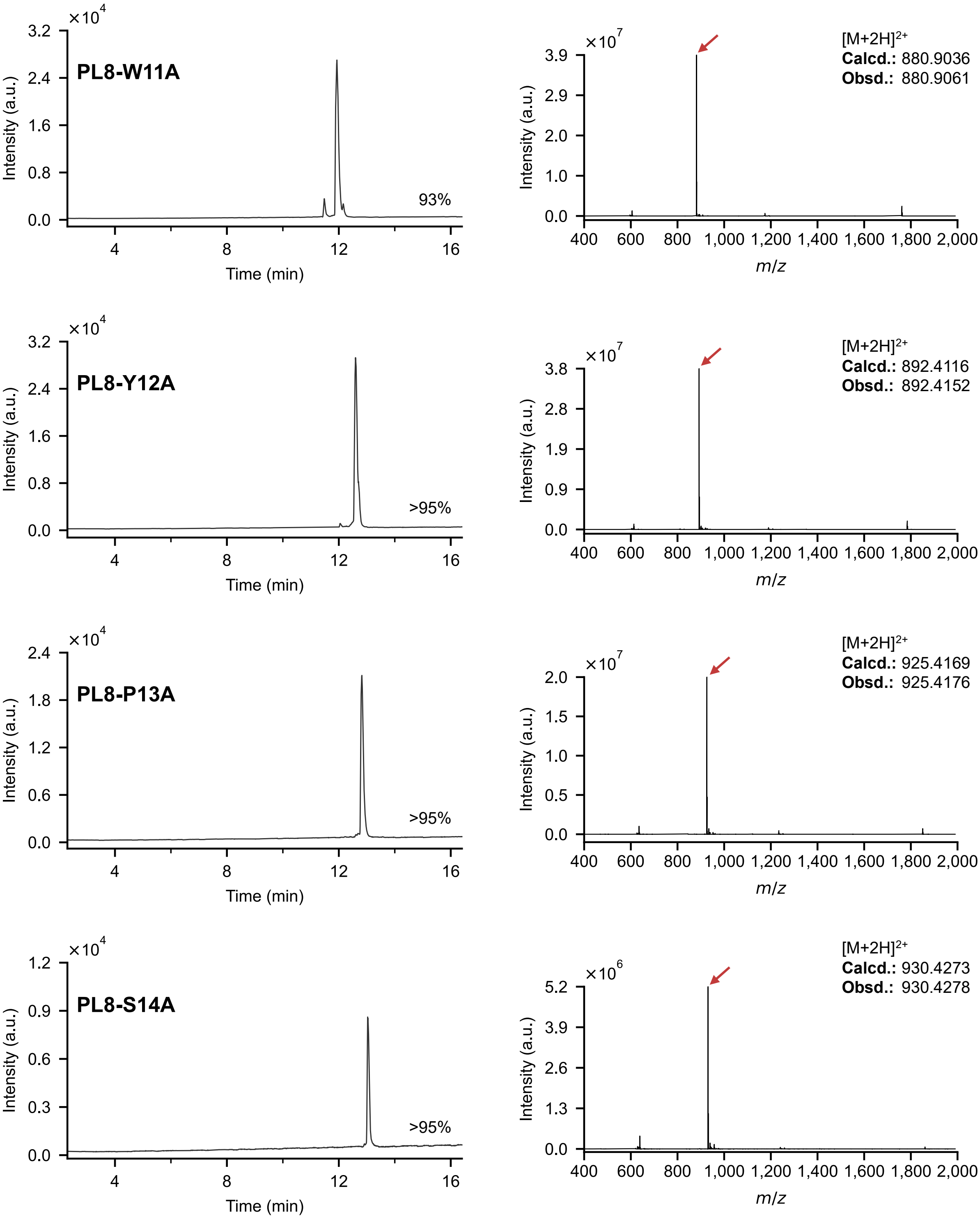

**Figure S4.** *(continued, 6 of 7)*

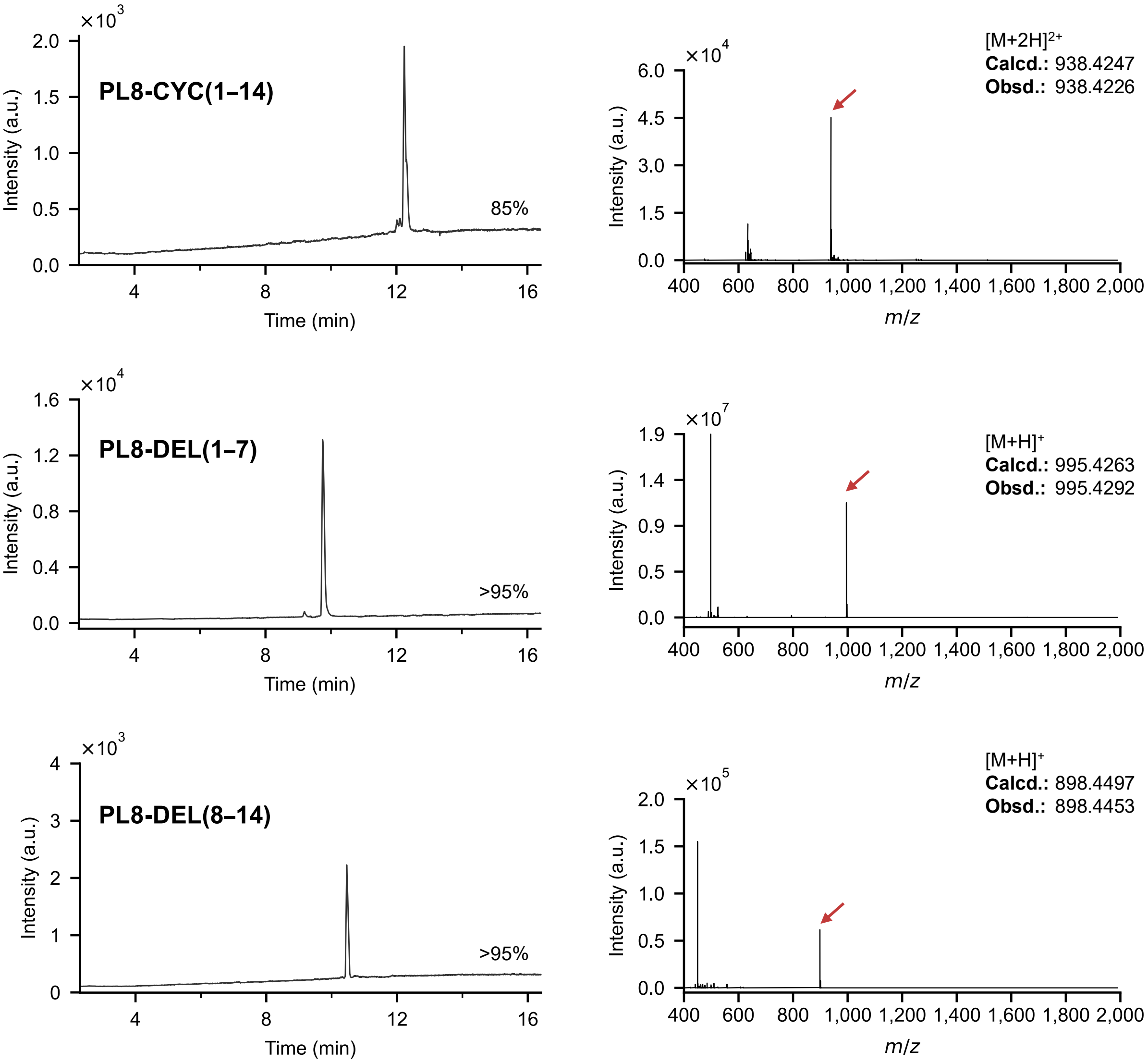

**Figure S4.** *(continued, 7 of 7)*

*Surface plasmon resonance*

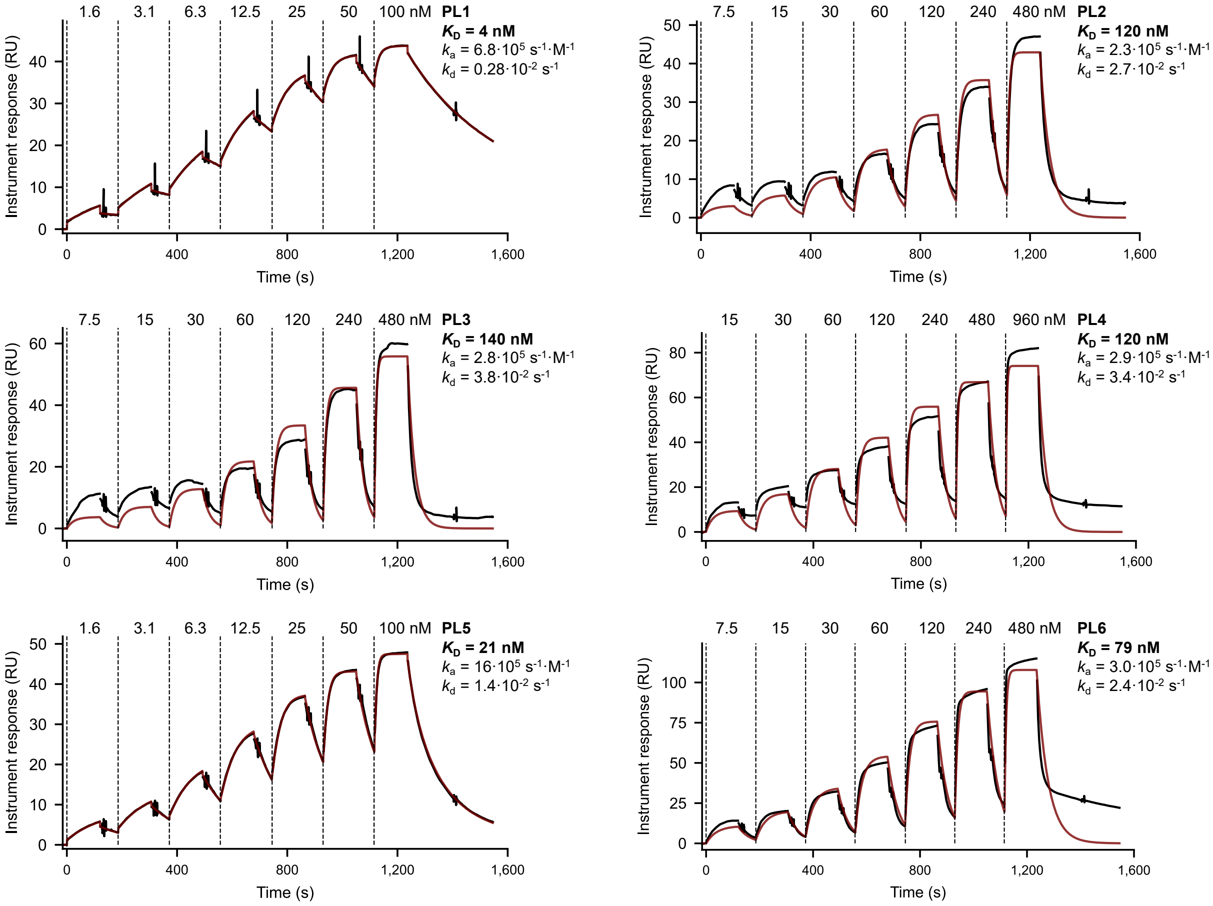

**Figure S5.** Surface plasmon resonance analysis of peptides binding to immobilized $PL^{pro}$. Experimental data (black) and fits (red) are shown. *(continued, 1 of 2)*

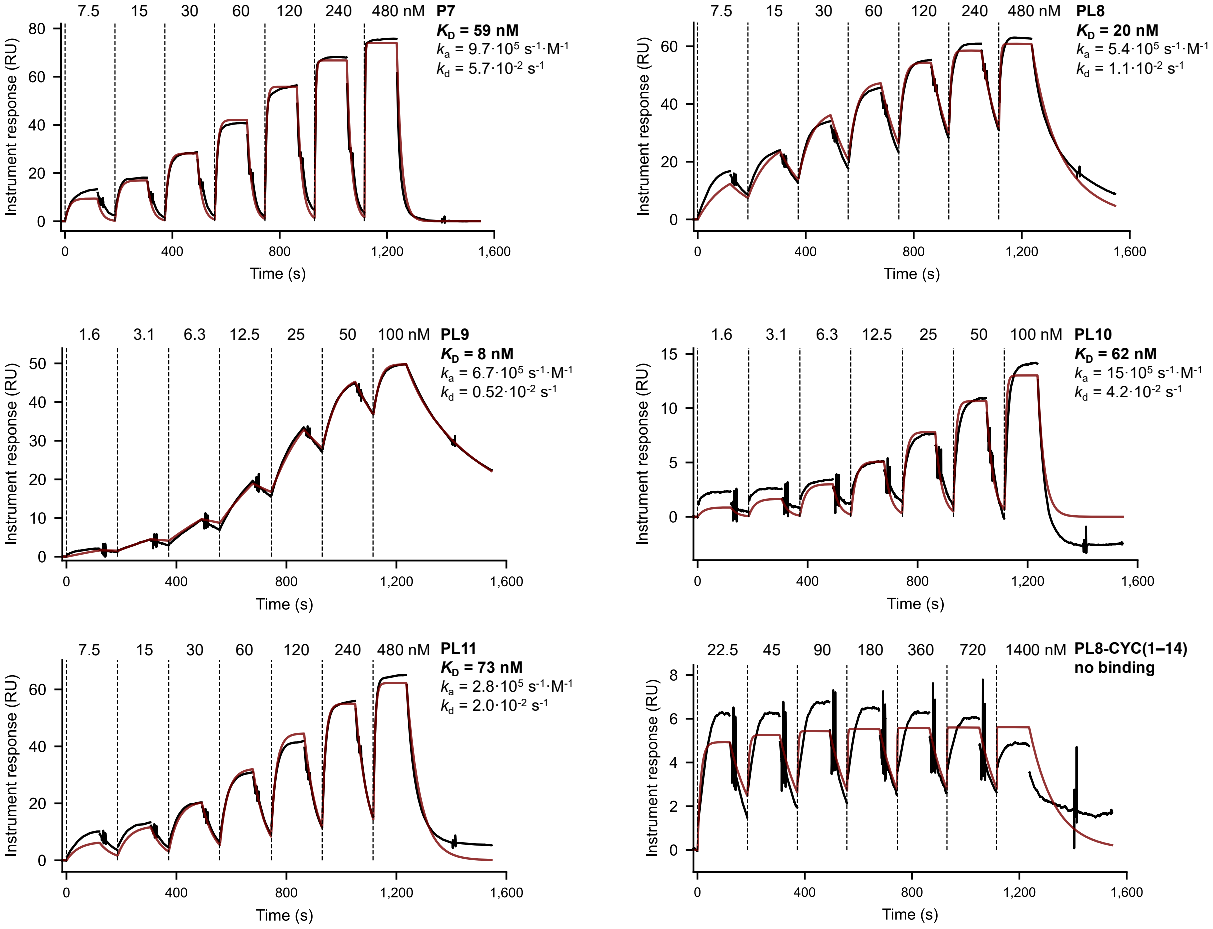

**Figure S5.** *(continued, 2 of 2)*

*Docking studies*

The complete set of predicted docking poses of **PL8** and the substrate nsp2↓nsp3-derived decapeptide Ac-TLKGGAPTKV-$NH_2$ is provided as a ChimeraX session file (**Data S1**). Corresponding docking scores, predicted affinities, clustering and SMILES codes of docked peptide molecules are in separate Excel files (**Table S4–7**). Python code used for docking and subsequent clustering is provided in Jupyter notebooks (**Code S1–2**).

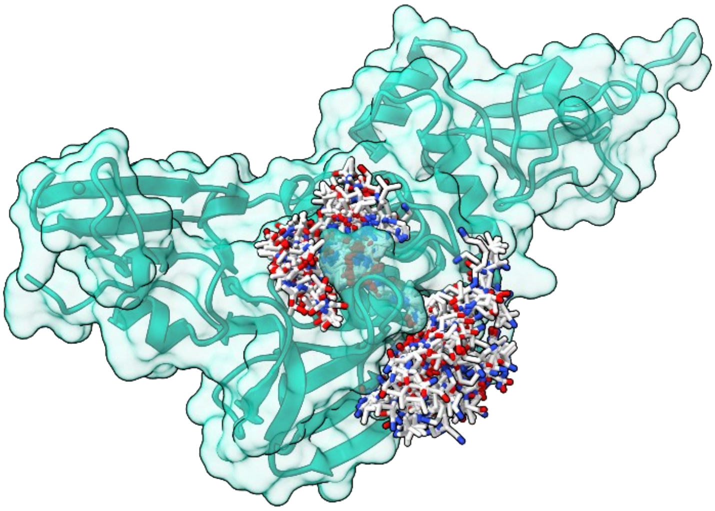

**Figure S6.** Positive control docking, showing all predicted binding poses of the main cluster A (63%) of the decapeptide Ac-TLKGGAPTKV-$NH_2$ substrate (white) predicted by GNINA whole-protein docking against SARS-CoV-2 $PL^{pro}$ (green; PDB: 7CJM).

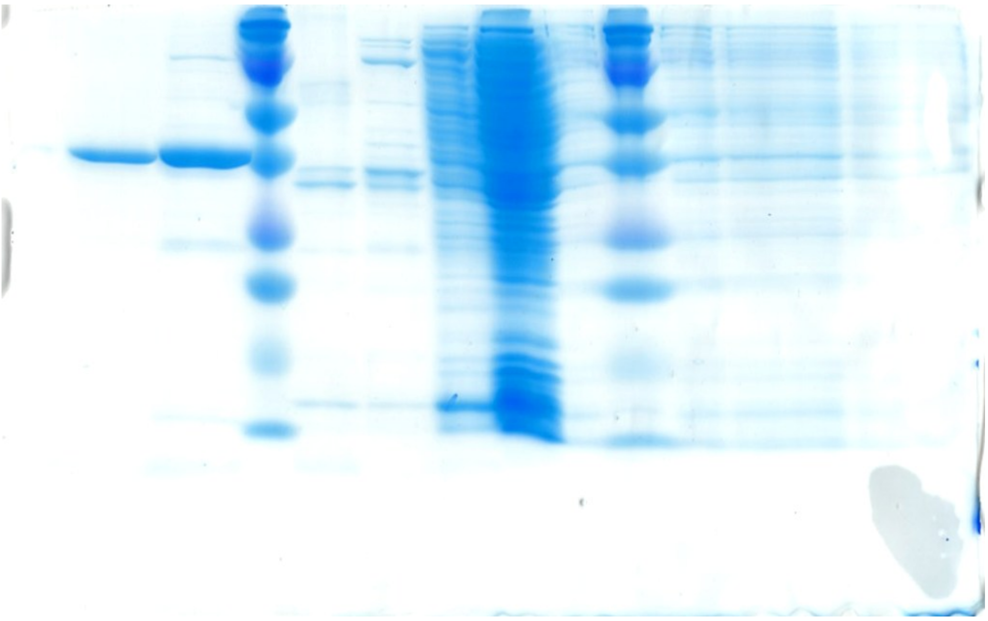

**Figure S7.** Uncropped Coomassie-stained SDS-PAGE gel of recombinantly expressed *in vivo* biotinylated SARS-CoV-2 $PL^{pro}$.

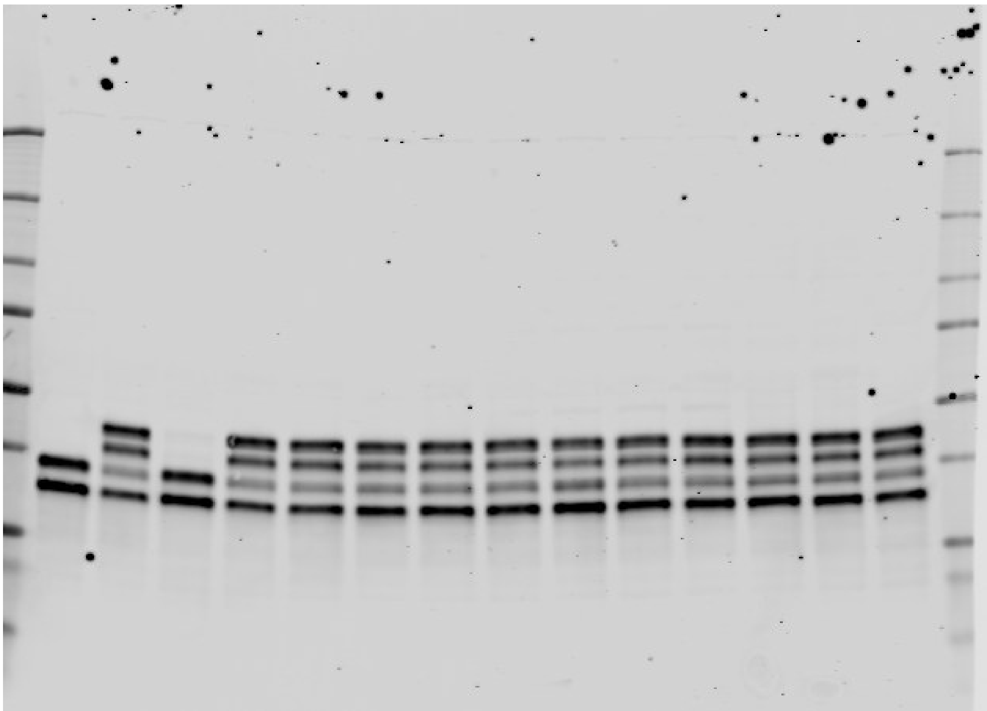

**Figure S8.** Uncropped USP18 immunoblot.

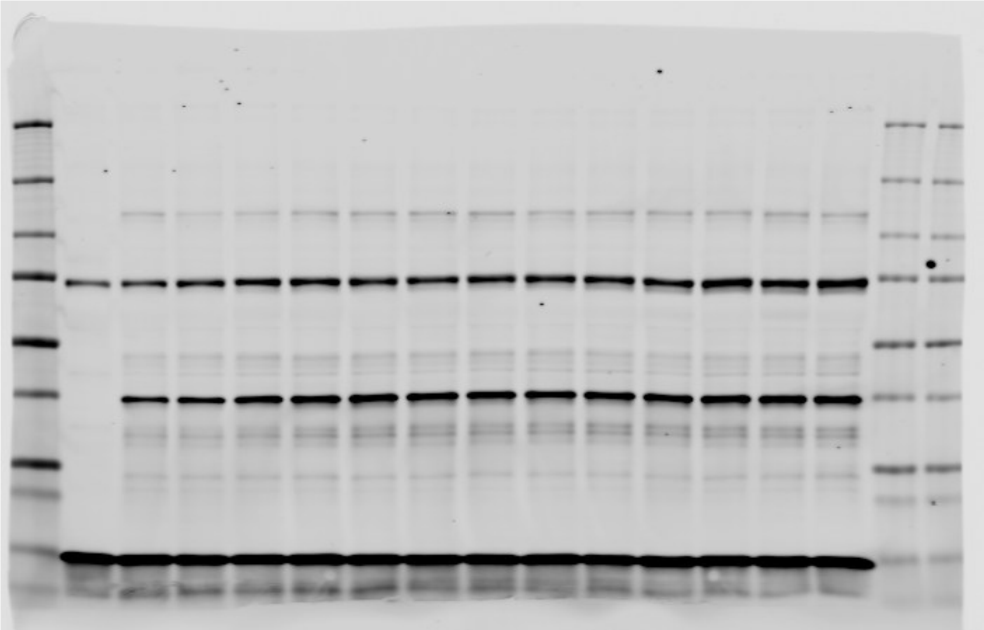

**Figure S9.** Uncropped ISG15 immunoblot.

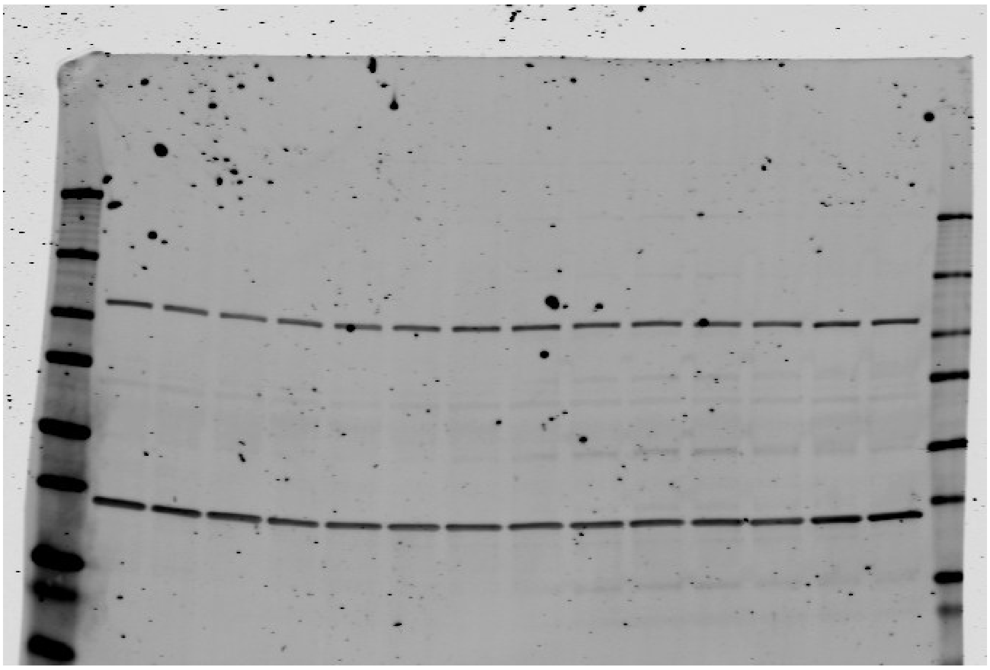

**Figure S10.** Uncropped GAPDH immunoblot.
