## Supporting Code & Data for "A Potent Lariat Peptide that Selectively Inhibits the SARS–CoV–2 Papain-Like Protease": CodeS1.ipynb

```
# %% [markdown]
# GNINA Parallel Docking

**Version 0.1.7 | 25 Aug 2026**  
**@s_ullr**

Parallel docking workflow for running multiple independent GNINA calculations for one or more ligand SDF files. File paths, docking parameters, compute settings, random seeds, and the search region are defined in the `USER INPUT` section.

## Requirements
* Python 3
* GNINA v1.3.2
* Prepared receptor PDB file
* Prepared ligand SDF file(s)
* Writable output directory or mounted persistent storage

## Usage
* Set the working directory, GNINA path, receptor file, ligand file(s), output directory, and `JOB_NAME` in the `USER INPUT` section.
* Add one or more ligand SDF files to `LIGAND_FILES`. Each ligand is docked independently `RUNS_PER_LIGAND` times.
* Set `BOX = None` for whole-protein docking. For focused docking, provide the search-box center and dimensions in the `BOX` dictionary. The search-box center and dimensions are specified in Å.
* `EXHAUSTIVENESS` and `NUM_MODES` define the docking search and number of retained poses.
* `PARALLEL_JOBS` controls the number of simultaneous GNINA calculations. `CPU_PER_JOB` and `GPU_DEVICE` define the compute resources assigned to each process.
* Set `SEEDS = None` to allow GNINA to generate a random seed for each run. Alternatively, provide one fixed seed per replicate.
* Each docking run writes a compressed docked-pose SDF and a GNINA log file to `OUTPUT_DIR`. Output filenames contain `JOB_NAME`, ligand number, and replicate number.
* Docking progress is displayed for all active runs and updated from GNINA's native progress output.

## Notes
* Settings shown here are representative of the A1 focused docking of PL8 against PLpro (PDB: 7CJM).
* Twelve independent docking runs were performed with twelve retained poses per run.
* Calculations were run on a Vast.ai cloud instance equipped with an NVIDIA GeForce RTX 3060 Ti GPU and an AMD EPYC 9654 CPU.

# %% [code]
# USER INPUT
# ============================================================

from pathlib import Path
from concurrent.futures import ThreadPoolExecutor
from IPython.display import clear_output
import subprocess
import os
import pty
import select
import errno
import threading

WORK_DIR = Path("/workspace")

GNINA_PATH = WORK_DIR / "gnina_software" / "gnina"
RECEPTOR_FILE = WORK_DIR / "rec.pdb"

LIGAND_FILES = [
    WORK_DIR / "lig_01.sdf",
]

OUTPUT_DIR = WORK_DIR / "gnina_results"
JOB_NAME = "7CJM_PL8_A1"

# Docking parameters
EXHAUSTIVENESS = 128
NUM_MODES = 12
RUNS_PER_LIGAND = 12
SEEDS = None

# Computing parameters
PARALLEL_JOBS = 4
CPU_PER_JOB = 24
GPU_DEVICE = 0

# Search box
# Set BOX = None for whole-protein docking.

BOX = {
    "center_x": -2.6894,
    "center_y": 23.1623,
    "center_z": 3.2197,
    "size_x": 43.1205,
    "size_y": 37.8770,
    "size_z": 30.0813,
}

# %% [code]
# GNINA DOCKING
# ============================================================

for file in [GNINA_PATH, RECEPTOR_FILE, *LIGAND_FILES]:
    if not file.exists():
        raise FileNotFoundError(f"Required file not found: {file}")

if SEEDS is not None and len(SEEDS) != RUNS_PER_LIGAND:
    raise ValueError("Number of SEEDS must equal RUNS_PER_LIGAND.")

OUTPUT_DIR.mkdir(parents=True, exist_ok=True)

jobs = [
    (ligand_file, ligand_number, replicate)
    for ligand_number, ligand_file in enumerate(LIGAND_FILES, start=1)
    for replicate in range(1, RUNS_PER_LIGAND + 1)
]

PRINT_LOCK = threading.Lock()

PROGRESS = {}

def show_progress(label, percent=None, status=None):
    with PRINT_LOCK:
        PROGRESS[label] = status if status else percent

        clear_output(wait=True)

        for name, value in sorted(PROGRESS.items()):
            if value in ("FINISHED", "FAILED"):
                print(f"{name} [{value}]")
            else:
                blocks = value // 2
                bar = "█" * blocks + "░" * (50 - blocks)
                print(f"{name} [DOCKING] {bar} {value:3d}%")

def run_docking(job):
    ligand_file, ligand_number, replicate = job

    run_name = (
        f"{JOB_NAME}_lig_{ligand_number:02d}_rep_{replicate:02d}"
    )

    label = f"lig_{ligand_number:02d}_rep_{replicate:02d}"

    show_progress(label, 0)

    output_file = OUTPUT_DIR / f"{run_name}_docked.sdf.gz"
    log_file = OUTPUT_DIR / f"{run_name}_log.txt"

    command = [
        str(GNINA_PATH),
        "-r", str(RECEPTOR_FILE),
        "-l", str(ligand_file),
    ]

    if BOX is None:
        command += [
            "--autobox_ligand", str(RECEPTOR_FILE),
        ]
    else:
        command += [
            "--center_x", str(BOX["center_x"]),
            "--center_y", str(BOX["center_y"]),
            "--center_z", str(BOX["center_z"]),
            "--size_x", str(BOX["size_x"]),
            "--size_y", str(BOX["size_y"]),
            "--size_z", str(BOX["size_z"]),
        ]

    if SEEDS is not None:
        command += ["--seed", str(SEEDS[replicate - 1])]

    command += [
        "--exhaustiveness", str(EXHAUSTIVENESS),
        "--num_modes", str(NUM_MODES),
        "--cpu", str(CPU_PER_JOB),
        "--device", str(GPU_DEVICE),
        "-o", str(output_file),
    ]

    master_fd, slave_fd = pty.openpty()
    process = subprocess.Popen(command, stdout=slave_fd, stderr=slave_fd)
    os.close(slave_fd)

    stars = 0
    progress_started = False
    tail = ""

    with open(log_file, "w", encoding="utf-8", buffering=1) as logfile:
        while True:
            ready, _, _ = select.select([master_fd], [], [], 1.0)

            if not ready:
                if process.poll() is not None:
                    break
                continue

            try:
                chunk = os.read(master_fd, 4096)
            except OSError as e:
                if e.errno == errno.EIO:
                    break
                raise

            if not chunk:
                break

            text = chunk.decode("utf-8", errors="replace")
            logfile.write(text.replace("\r", ""))
            logfile.flush()

            combined = tail + text

            if not progress_started and "|----|----" in combined:
                progress_started = True

            if progress_started:
                stars += text.count("*")
                percent = min(100, max(0, (stars - 1) * 2))
                show_progress(label, percent)

            tail = combined[-100:]

    os.close(master_fd)
    returncode = process.wait()

    if returncode == 0:
        show_progress(label, status="FINISHED")
    else:
        show_progress(label, status="FAILED")

    return run_name, returncode

with ThreadPoolExecutor(max_workers=PARALLEL_JOBS) as executor:
    results = list(executor.map(run_docking, jobs))

failed = [
    run_name
    for run_name, returncode in results
    if returncode != 0
]

if failed:
    raise RuntimeError(
        "GNINA failed for: " + ", ".join(failed)
    )
```
