## Supporting Code & Data for "A Potent Lariat Peptide that Selectively Inhibits the SARS–CoV–2 Papain-Like Protease": CodeS2.ipynb

````
# %% [markdown]
# GNINA Pose Clustering

**Version 0.1.4 | 31 Aug 2026**  
**@s_ullr**

Clusters GNINA docking poses by either the position of the complete ligand (`LIG`) or a user-defined ligand motif (`MOT`). The analysis uses direct RMSD in the fixed receptor coordinate frame; no ligand alignment or superposition is performed.

## Requirements
* Python 3
* NumPy
* SciPy
* scikit-learn
* RDKit
* Prepared receptor PDB file
* At least two independent GNINA docking-run SDF or SDF.gz files generated with the same ligand topology and receptor coordinate frame
* Writable output directory or mounted persistent storage

## Usage
* Place the individual docking-run SDF/SDF.gz files in `SDF_DIR`. No pre-combined `all_poses.sdf.gz` file is required.
* All SDF files in `SDF_DIR` are pooled before processing. Each input file is treated as one independent docking run.
* Set `CLUSTER_MODE = "LIG"` to cluster all poses using all ligand heavy atoms.
* Set `CLUSTER_MODE = "MOT"` to first retain only poses in which every motif group has at least one listed heavy atom strictly within `CONTACT_CUTOFF_A` of a receptor protein heavy atom, then cluster only the listed motif atoms.
* Output filenames contain `JOB_NAME` and the selected `LIG` or `MOT` mode.
* Native GNINA and input SDF properties are carried into the output CSV and SDF files. Properties written by a previous run are excluded so that stale annotations are not propagated.

## Notes
* The number of independent docking runs is not fixed, but at least two input run files are required because recurrence across independent runs is part of the minor-cluster acceptance rule.
* In the reported PL8 analysis, whole-ligand (`LIG`) clustering was performed using the 12 independent runs of the whole-protein docking experiment. Motif (`MOT`) clustering was performed on the pooled motif-contacting poses from the A1, A2, and whole-protein docking experiments.
* All input poses must have identical ligand atom ordering and topology and must already be expressed in the same receptor coordinate frame.
* `MOTIF_ATOMS` uses RDKit 0-based atom indices and is ligand-topology specific. The example mapping is the verified PL8 Val2-Leu4 (V2L4) side-chain heavy-atom mapping. For another ligand, inspect a representative input SDF with atom indices displayed or print the RDKit atom indices and element symbols, then map the desired motif on that exact ligand topology. The notebook prints the selected motif indices and element symbols before MOT clustering as an additional check.
* MOT contact filtering uses receptor protein heavy atoms from PDB `ATOM` records and a strict `< CONTACT_CUTOFF_A` criterion.
* MOT RMSD is atom-weighted over the listed motif heavy atoms and does not apply symmetry correction, matching the reported PL8 analysis.
* Major clusters are chosen by testing k = 2–12 and selecting the solution with the best silhouette score, which measures how well separated the clusters are. For further subdivision into minor clusters, each minor cluster must contain at least 3 poses and include poses from at least 2 independent docking runs. If several valid solutions perform similarly, the smallest k within 0.02 of the best silhouette score is selected. For the reported LIG workflow, minor clustering was only accepted when the best valid silhouette score was at least 0.25, whereas this additional cutoff was not used for the MOT workflow. All of these settings can be easily changed at the top of the clustering cell.
* GNINA native properties such as `Energy`, `minimizedAffinity`, `CNNscore`, and `CNNaffinity` are preserved as written. `Energy` is not used as the GNINA docking-affinity score. Clustering is coordinate-based; `minimizedAffinity` is used only as a deterministic tie-break when equal-population clusters are assigned names.

### Appendix
For finding motif atom indices a quick RDKit check of a representative SDF can print the 0-based atom indices and element symbols:

```python
import gzip
from rdkit import Chem

with gzip.open("run_01_docked.sdf.gz", "rb") as handle:
    mol = next(m for m in Chem.ForwardSDMolSupplier(handle, removeHs=False) if m)

for atom in mol.GetAtoms():
    print(atom.GetIdx(), atom.GetSymbol())
```

Use the same SDF in a molecular viewer with atom labels to verify which indices belong to the motif. Only the motif heavy atoms intended for contact filtering and RMSD clustering should be listed.


# %% [code]
# USER INPUT
# ============================================================

from pathlib import Path

CLUSTER_MODE = "LIG"     # "LIG" or "MOT"
JOB_NAME = "7CJM_PL8"

WORK_DIR = Path("/workspace")

SDF_DIR = WORK_DIR / "sdf_gz_files"
RECEPTOR_FILE = WORK_DIR / "rec.pdb"
OUTPUT_DIR = WORK_DIR / "clustering_results"

# Motif settings used only in MOT mode
CONTACT_CUTOFF_A = 4.0

MOTIF_ATOMS = {
    "Val2": [44, 45, 46],
    "Leu4": [65, 66, 67, 68],
}


# %% [code]
# CLUSTERING RULES USED FOR THE REPORTED ANALYSIS
# ============================================================

LIG_RULES = {
    "max_major_k": 12,
    "max_minor_k": 6,
    "min_minor_poses": 3,
    "min_minor_runs": 2,
    "min_minor_silhouette": 0.25,
    "minor_silhouette_tolerance": 0.02,
}

MOT_RULES = {
    "max_major_k": 12,
    "max_minor_k": 6,
    "min_minor_poses": 3,
    "min_minor_runs": 2,
    "min_minor_silhouette": None,
    "minor_silhouette_tolerance": 0.02,
}


# Derived properties from earlier clustering/evaluation steps are not
# treated as native input data in a new clustering analysis.
# Analysis-derived properties that may be inherited when a previously
# clustered/evaluated pose is reused as a docking input. They are deliberately
# removed from fresh outputs; the new GNINA properties written by the current
# docking run (e.g. minimizedAffinity, CNNscore, CNNaffinity) are retained.
INHERITED_ANALYSIS_PROPERTIES = {
    "MajorFamily",
    "MinorCluster",
    "SourcePoseID",
    "SourceRun",
    "SourcePoseInRun",
    "BindingEnergy_kcal_mol",
    "CNNPoseScore",
    "CNNPredicted_pK",
    "CNNCombinedScore",
    "IsMajorClusterMedoid",
    "IsMajorClusterBestEnergy",
    "IsMajorClusterBestCNNaffinity",
    "IsMinorClusterMedoid",
    "IsMinorClusterBestEnergy",
    "IsMinorClusterBestCNNaffinity",
    "Pose_ID",
    "Source_File",
    "Clustering_Mode",
    "Included_in_Clustering",
    "Major_Cluster",
    "Minor_Cluster",
    "Motif_Contact",
}

# GNINA appends the current docking-result properties after any properties
# inherited from the input ligand. When a carried-over analysis block is
# detected, retain Energy (if present) plus the current GNINA block beginning
# with minimizedAffinity, and discard the inherited analysis history.
FRESH_GNINA_START_PROPERTY = "minimizedAffinity"
CARRYOVER_PROPERTIES_TO_PRESERVE = {"Energy"}


# IMPORTS
# ============================================================

import csv
import gzip
import math
import re
import shutil
from zipfile import ZipFile, ZIP_DEFLATED

import numpy as np
from rdkit import Chem, RDLogger
from scipy.cluster.hierarchy import linkage, fcluster
from scipy.spatial.distance import squareform
from sklearn.cluster import AgglomerativeClustering
from sklearn.metrics import silhouette_score

RDLogger.DisableLog("rdApp.warning")


# HELPERS
# ============================================================

GREEK_MAJOR_NAMES = [
    "Alpha", "Beta", "Gamma", "Delta", "Epsilon", "Zeta",
    "Eta", "Theta", "Iota", "Kappa", "Lambda", "Mu",
]


def strip_sdf_suffix(path):
    name = Path(path).name
    lower = name.lower()
    if lower.endswith(".sdf.gz"):
        return name[:-7]
    if lower.endswith(".sdf"):
        return name[:-4]
    return Path(name).stem


def is_derived_analysis_property(prop_name, motif_labels):
    if prop_name in INHERITED_ANALYSIS_PROPERTIES:
        return True

    if prop_name in {f"{label}_min_A" for label in motif_labels}:
        return True

    return False


def select_current_input_properties(mol, motif_labels):
    """Select properties belonging to the current docking result."""
    prop_names = list(mol.GetPropNames())

    inherited_analysis_present = any(
        is_derived_analysis_property(name, motif_labels)
        for name in prop_names
    )
    embedded_separator_present = any(
        "$$$$" in mol.GetProp(name)
        for name in prop_names
    )
    fresh_start_present = FRESH_GNINA_START_PROPERTY in prop_names

    carried_over_history = bool(
        fresh_start_present
        and (inherited_analysis_present or embedded_separator_present)
    )

    if carried_over_history:
        fresh_start = prop_names.index(FRESH_GNINA_START_PROPERTY)
        selected = [
            name
            for name in prop_names
            if name in CARRYOVER_PROPERTIES_TO_PRESERVE
        ]
        selected.extend(
            name
            for name in prop_names[fresh_start:]
            if not is_derived_analysis_property(name, motif_labels)
        )
    else:
        selected = [
            name
            for name in prop_names
            if not is_derived_analysis_property(name, motif_labels)
        ]

    return list(dict.fromkeys(selected)), carried_over_history


def find_input_sdfs(folder):
    folder = Path(folder)
    files = sorted(
        [
            path
            for path in folder.iterdir()
            if path.is_file()
            and (
                path.name.lower().endswith(".sdf")
                or path.name.lower().endswith(".sdf.gz")
            )
        ],
        key=lambda path: path.name.lower(),
    )
    return files


def read_sdf(path):
    path = Path(path)

    if path.name.lower().endswith(".gz"):
        handle = gzip.open(path, "rb")
    else:
        handle = open(path, "rb")

    molecules = []

    with handle:
        supplier = Chem.ForwardSDMolSupplier(
            handle,
            removeHs=False,
            sanitize=True,
        )

        for pose_number, mol in enumerate(supplier, start=1):
            if mol is None:
                raise RuntimeError(
                    f"Could not read pose {pose_number} from {path.name}."
                )
            molecules.append(mol)

    if not molecules:
        raise RuntimeError(f"No readable poses found in {path.name}.")

    return molecules


def topology_signature(mol):
    heavy_indices = [
        atom.GetIdx()
        for atom in mol.GetAtoms()
        if atom.GetAtomicNum() > 1
    ]

    atom_signature = tuple(
        (
            mol.GetAtomWithIdx(i).GetAtomicNum(),
            mol.GetAtomWithIdx(i).GetFormalCharge(),
            mol.GetAtomWithIdx(i).GetIsotope(),
            int(mol.GetAtomWithIdx(i).GetIsAromatic()),
            int(mol.GetAtomWithIdx(i).GetChiralTag()),
        )
        for i in heavy_indices
    )

    old_to_heavy = {
        old_index: new_index
        for new_index, old_index in enumerate(heavy_indices)
    }

    bonds = []

    for bond in mol.GetBonds():
        a = bond.GetBeginAtomIdx()
        b = bond.GetEndAtomIdx()

        if a in old_to_heavy and b in old_to_heavy:
            ha, hb = sorted((old_to_heavy[a], old_to_heavy[b]))
            bonds.append(
                (
                    ha,
                    hb,
                    str(bond.GetBondType()),
                    int(bond.GetIsAromatic()),
                )
            )

    return (
        tuple(heavy_indices),
        atom_signature,
        tuple(sorted(bonds)),
    )


def coordinates(mol, atom_indices):
    conf = mol.GetConformer()
    return np.array(
        [
            [
                conf.GetAtomPosition(i).x,
                conf.GetAtomPosition(i).y,
                conf.GetAtomPosition(i).z,
            ]
            for i in atom_indices
        ],
        dtype=float,
    )


def pairwise_direct_rmsd(coord_stack):
    n_poses = len(coord_stack)
    matrix = np.zeros((n_poses, n_poses), dtype=float)

    for i in range(n_poses - 1):
        difference = coord_stack[i + 1:] - coord_stack[i]
        rmsd = np.sqrt(
            np.mean(
                np.sum(difference * difference, axis=2),
                axis=1,
            )
        )
        matrix[i, i + 1:] = rmsd
        matrix[i + 1:, i] = rmsd

    return matrix


def read_receptor_heavy_atoms(pdb_path):
    protein_coords = []

    with open(pdb_path, "r", encoding="utf-8") as handle:
        for line in handle:
            # Match the reported PL8 analysis: protein ATOM records only.
            if not line.startswith("ATOM  "):
                continue

            atom_name = line[12:16].strip()
            element = line[76:78].strip().upper()

            if not element:
                element = re.sub(r"[^A-Za-z]", "", atom_name)[:1].upper()

            if element == "H":
                continue

            try:
                xyz = [
                    float(line[30:38]),
                    float(line[38:46]),
                    float(line[46:54]),
                ]
            except ValueError:
                continue

            protein_coords.append(xyz)

    if not protein_coords:
        raise RuntimeError(
            f"No receptor heavy atoms were read from {pdb_path}."
        )

    return np.asarray(protein_coords, dtype=float)


def get_tiebreak_affinity(mol):
    # GNINA writes the minimized docking affinity as minimizedAffinity.
    # BindingEnergy_kcal_mol is accepted only as a compatibility fallback
    # for previously aggregated PL8 files.
    for name in ("minimizedAffinity", "BindingEnergy_kcal_mol"):
        if mol.HasProp(name):
            try:
                return float(mol.GetProp(name))
            except ValueError:
                pass

    return math.inf


def cluster_labels(distance_matrix, k, mode):
    if mode == "LIG":
        try:
            model = AgglomerativeClustering(
                n_clusters=k,
                metric="precomputed",
                linkage="average",
            )
        except TypeError:
            model = AgglomerativeClustering(
                n_clusters=k,
                affinity="precomputed",
                linkage="average",
            )
        return model.fit_predict(distance_matrix)

    condensed = squareform(distance_matrix, checks=False)
    tree = linkage(condensed, method="average")
    return fcluster(tree, k, criterion="maxclust")


def sort_groups(labels, global_indices, records):
    groups = []

    for raw_label in sorted(set(labels)):
        local_indices = np.where(labels == raw_label)[0]
        global_group = global_indices[local_indices]

        finite_affinities = [
            records[int(i)]["tiebreak_affinity"]
            for i in global_group
            if math.isfinite(records[int(i)]["tiebreak_affinity"])
        ]

        best_affinity = (
            min(finite_affinities)
            if finite_affinities
            else math.inf
        )

        groups.append(
            (
                raw_label,
                len(global_group),
                best_affinity,
            )
        )

    groups.sort(
        key=lambda row: (
            -row[1],
            row[2],
            str(row[0]),
        )
    )

    return groups


def name_major_clusters(raw_labels, records, mode):
    global_indices = np.arange(len(raw_labels))
    groups = sort_groups(raw_labels, global_indices, records)

    if mode == "LIG":
        names = [chr(ord("A") + i) for i in range(len(groups))]
    else:
        if len(groups) > len(GREEK_MAJOR_NAMES):
            raise RuntimeError("Too many major MOT clusters for the name table.")
        names = GREEK_MAJOR_NAMES[:len(groups)]

    mapping = {
        raw_label: names[i]
        for i, (raw_label, _, _) in enumerate(groups)
    }

    return np.array(
        [mapping[label] for label in raw_labels],
        dtype=object,
    )


def name_minor_clusters(raw_labels, global_indices, records, major_name):
    groups = sort_groups(raw_labels, global_indices, records)

    mapping = {
        raw_label: f"{major_name}{i + 1}"
        for i, (raw_label, _, _) in enumerate(groups)
    }

    return np.array(
        [mapping[label] for label in raw_labels],
        dtype=object,
    )


def write_sdf_gz(molecules, output_path):
    output_path = Path(output_path)
    temporary_sdf = output_path.with_suffix("")

    writer = Chem.SDWriter(str(temporary_sdf))
    for mol in molecules:
        writer.write(mol)
    writer.close()

    with open(temporary_sdf, "rb") as source:
        with gzip.open(output_path, "wb") as target:
            shutil.copyfileobj(source, target)

    temporary_sdf.unlink()

    with gzip.open(output_path, "rb") as handle:
        supplier = Chem.ForwardSDMolSupplier(
            handle,
            removeHs=False,
            sanitize=False,
        )
        count = sum(mol is not None for mol in supplier)

    if count != len(molecules):
        raise RuntimeError(
            f"{output_path.name}: expected {len(molecules)} molecules, "
            f"read back {count}."
        )


def output_molecule(record, motif_labels):
    mol = Chem.Mol(record["mol"])

    keep_native = set(record["native_properties"])
    for prop_name in list(mol.GetPropNames()):
        if prop_name not in keep_native:
            mol.ClearProp(prop_name)

    if record["discard_inherited_title"]:
        mol.SetProp("_Name", record["pose_id"])

    mol.SetProp("Pose_ID", record["pose_id"])
    mol.SetProp("Source_File", record["source_file"])
    mol.SetProp("Clustering_Mode", CLUSTER_MODE)
    mol.SetProp(
        "Included_in_Clustering",
        str(bool(record["included"])),
    )

    if record["major_cluster"]:
        mol.SetProp("Major_Cluster", record["major_cluster"])
    if record["minor_cluster"]:
        mol.SetProp("Minor_Cluster", record["minor_cluster"])

    if CLUSTER_MODE == "MOT":
        mol.SetProp("Motif_Contact", str(bool(record["motif_contact"])))
        for label in motif_labels:
            value = record["motif_min_distances"].get(label)
            if value is not None:
                mol.SetProp(f"{label}_min_A", f"{value:.6f}")

    return mol


# INPUT VALIDATION AND POSE LOADING
# ============================================================

CLUSTER_MODE = str(CLUSTER_MODE).upper().strip()

if CLUSTER_MODE not in {"LIG", "MOT"}:
    raise ValueError('CLUSTER_MODE must be "LIG" or "MOT".')

SDF_DIR = Path(SDF_DIR)
RECEPTOR_FILE = Path(RECEPTOR_FILE)
OUTPUT_DIR = Path(OUTPUT_DIR)

if not SDF_DIR.exists():
    raise FileNotFoundError(f"SDF folder not found: {SDF_DIR}")

if not RECEPTOR_FILE.exists():
    raise FileNotFoundError(f"Receptor PDB not found: {RECEPTOR_FILE}")

input_files = find_input_sdfs(SDF_DIR)

if len(input_files) < 2:
    raise RuntimeError(
        "At least two independent docking-run SDF/SDF.gz files are required."
    )

OUTPUT_DIR.mkdir(parents=True, exist_ok=True)

rules = LIG_RULES if CLUSTER_MODE == "LIG" else MOT_RULES
motif_labels = list(MOTIF_ATOMS)

if CLUSTER_MODE == "MOT":
    if not motif_labels:
        raise ValueError("MOTIF_ATOMS is empty.")

    all_motif_indices = [
        atom_index
        for indices in MOTIF_ATOMS.values()
        for atom_index in indices
    ]

    if len(all_motif_indices) != len(set(all_motif_indices)):
        raise ValueError("MOTIF_ATOMS contains duplicate atom indices.")

records = []
native_property_names = []
native_property_seen = set()
reference_signature = None
heavy_atom_indices = None

for input_file in input_files:
    molecules = read_sdf(input_file)
    run_id = input_file.name

    for pose_number, mol in enumerate(molecules, start=1):
        signature = topology_signature(mol)

        if reference_signature is None:
            reference_signature = signature
            heavy_atom_indices = list(signature[0])
        elif signature != reference_signature:
            raise RuntimeError(
                f"Ligand topology differs in {input_file.name}, pose {pose_number}. "
                "All input poses must use identical atom ordering and topology."
            )

        input_property_names, carried_over_history = select_current_input_properties(
            mol,
            motif_labels,
        )

        for prop_name in input_property_names:
            if prop_name not in native_property_seen:
                native_property_seen.add(prop_name)
                native_property_names.append(prop_name)

        pose_id = f"{strip_sdf_suffix(input_file)}_P{pose_number:02d}"
        sdf_name = (
            ""
            if carried_over_history
            else (mol.GetProp("_Name") if mol.HasProp("_Name") else "")
        )

        native_properties = {
            prop_name: mol.GetProp(prop_name)
            for prop_name in input_property_names
        }

        records.append(
            {
                "mol": mol,
                "pose_id": pose_id,
                "sdf_name": sdf_name,
                "source_file": input_file.name,
                "run_id": run_id,
                "native_properties": native_properties,
                "discard_inherited_title": carried_over_history,
                "tiebreak_affinity": get_tiebreak_affinity(mol),
                "included": True,
                "motif_contact": None,
                "motif_min_distances": {},
                "major_cluster": "",
                "minor_cluster": "",
            }
        )

print(f"Mode: {CLUSTER_MODE}")
print(f"Independent docking runs: {len(input_files)}")
print(f"Total poses: {len(records)}")
print(f"Ligand heavy atoms: {len(heavy_atom_indices)}")

n_carried_over = sum(record["discard_inherited_title"] for record in records)
if n_carried_over:
    print(
        f"Fresh GNINA metadata selected for {n_carried_over} poses; "
        "inherited input-analysis metadata was discarded."
    )


# MOTIF FILTER
# ============================================================

if CLUSTER_MODE == "MOT":
    first_mol = records[0]["mol"]
    n_atoms = first_mol.GetNumAtoms()

    print("Motif mapping:")

    for label, indices in MOTIF_ATOMS.items():
        if not indices:
            raise ValueError(f"MOTIF_ATOMS[{label!r}] is empty.")

        if any(i < 0 or i >= n_atoms for i in indices):
            raise ValueError(
                f"MOTIF_ATOMS[{label!r}] contains an atom index outside 0-{n_atoms - 1}."
            )

        symbols = [
            first_mol.GetAtomWithIdx(i).GetSymbol()
            for i in indices
        ]

        if any(symbol == "H" for symbol in symbols):
            raise ValueError(
                f"MOTIF_ATOMS[{label!r}] contains hydrogen atoms. "
                "Use side-chain heavy atoms only."
            )

        print(f"  {label}: {indices} -> {', '.join(symbols)}")

    receptor_coords = read_receptor_heavy_atoms(RECEPTOR_FILE)
    motif_atom_indices = [
        atom_index
        for label in motif_labels
        for atom_index in MOTIF_ATOMS[label]
    ]

    for record in records:
        contact_flags = []

        for label, indices in MOTIF_ATOMS.items():
            motif_coords = coordinates(record["mol"], indices)
            distances = np.linalg.norm(
                motif_coords[:, None, :]
                - receptor_coords[None, :, :],
                axis=2,
            )

            minimum_distance = float(distances.min())
            record["motif_min_distances"][label] = minimum_distance
            contact_flags.append(minimum_distance < CONTACT_CUTOFF_A)

        record["motif_contact"] = bool(all(contact_flags))
        record["included"] = record["motif_contact"]

    included_records = [record for record in records if record["included"]]

    print(
        f"Motif-contacting poses: {len(included_records)}/{len(records)} "
        f"(strictly < {CONTACT_CUTOFF_A:.2f} A for every motif group)"
    )

    if len(included_records) < 3:
        raise RuntimeError(
            "Fewer than three poses passed the MOT contact filter; clustering is not possible."
        )

else:
    included_records = records
    motif_atom_indices = None


# DIRECT RMSD MATRIX IN THE FIXED RECEPTOR FRAME
# ============================================================

if CLUSTER_MODE == "LIG":
    coord_stack = np.stack(
        [
            coordinates(record["mol"], heavy_atom_indices)
            for record in included_records
        ]
    )
else:
    coord_stack = np.stack(
        [
            coordinates(record["mol"], motif_atom_indices)
            for record in included_records
        ]
    )

rmsd_matrix = pairwise_direct_rmsd(coord_stack)
n_included = len(included_records)


# LEVEL 1: MAJOR CLUSTERS
# ============================================================

major_candidates = []
max_major_k = min(rules["max_major_k"], n_included - 1)

for k in range(2, max_major_k + 1):
    raw_labels = cluster_labels(rmsd_matrix, k, CLUSTER_MODE)
    score = float(
        silhouette_score(
            rmsd_matrix,
            raw_labels,
            metric="precomputed",
        )
    )

    major_candidates.append(
        {
            "k": k,
            "score": score,
            "labels": raw_labels,
        }
    )

if not major_candidates:
    raise RuntimeError("Too few poses for major-cluster selection.")

selected_major = max(
    major_candidates,
    key=lambda row: (row["score"], -row["k"]),
)

major_labels = name_major_clusters(
    selected_major["labels"],
    included_records,
    CLUSTER_MODE,
)

print(
    f"Major clusters: k={selected_major['k']} | "
    f"silhouette={selected_major['score']:.6f}"
)

for name in sorted(set(major_labels), key=lambda x: list(dict.fromkeys(major_labels)).index(x)):
    print(f"  {name}: {int(np.sum(major_labels == name))}")


# LEVEL 2: MINOR CLUSTERS
# ============================================================

minor_labels = np.empty(n_included, dtype=object)
selected_minor_k = {}

major_order = list(dict.fromkeys(major_labels))

for major_name in major_order:
    major_indices = np.where(major_labels == major_name)[0]
    major_matrix = rmsd_matrix[np.ix_(major_indices, major_indices)]
    candidates = []

    max_minor_k = min(
        rules["max_minor_k"],
        len(major_indices) - 1,
    )

    for k in range(2, max_minor_k + 1):
        raw_labels = cluster_labels(major_matrix, k, CLUSTER_MODE)
        score = float(
            silhouette_score(
                major_matrix,
                raw_labels,
                metric="precomputed",
            )
        )

        valid = True

        for raw_cluster in sorted(set(raw_labels)):
            local_indices = np.where(raw_labels == raw_cluster)[0]
            global_indices = major_indices[local_indices]

            cluster_size = len(global_indices)
            run_count = len(
                {
                    included_records[int(i)]["run_id"]
                    for i in global_indices
                }
            )

            if cluster_size < rules["min_minor_poses"]:
                valid = False

            if run_count < rules["min_minor_runs"]:
                valid = False

        if valid:
            candidates.append(
                {
                    "k": k,
                    "score": score,
                    "labels": raw_labels,
                }
            )

    if not candidates:
        selected_minor_k[major_name] = 1
        minor_labels[major_indices] = f"{major_name}1"
        continue

    best_score = max(row["score"] for row in candidates)
    minimum_silhouette = rules["min_minor_silhouette"]

    if (
        minimum_silhouette is not None
        and best_score < minimum_silhouette
    ):
        selected_minor_k[major_name] = 1
        minor_labels[major_indices] = f"{major_name}1"
        continue

    eligible = [
        row
        for row in candidates
        if row["score"]
        >= best_score - rules["minor_silhouette_tolerance"]
    ]

    selected = min(eligible, key=lambda row: row["k"])
    selected_minor_k[major_name] = selected["k"]

    named_labels = name_minor_clusters(
        selected["labels"],
        major_indices,
        included_records,
        major_name,
    )

    minor_labels[major_indices] = named_labels

print("Minor clusters:")
for major_name in major_order:
    print(
        f"  {major_name}: {selected_minor_k[major_name]} minor cluster(s)"
    )

for label in list(dict.fromkeys(minor_labels)):
    print(f"    {label}: {int(np.sum(minor_labels == label))}")


# WRITE CLUSTER ASSIGNMENTS BACK TO ALL RECORDS
# ============================================================

for included_index, record in enumerate(included_records):
    record["major_cluster"] = str(major_labels[included_index])
    record["minor_cluster"] = str(minor_labels[included_index])


# OUTPUT CSV AND SDF FILES
# ============================================================

prefix = f"{JOB_NAME}_{CLUSTER_MODE}"
csv_path = OUTPUT_DIR / f"{prefix}_clusters.csv"
zip_path = OUTPUT_DIR / f"{prefix}_clustering.zip"

common_columns = [
    "Pose_ID",
    "SDF_Name",
    "Source_File",
]

analysis_columns = [
    "Clustering_Mode",
    "Included_in_Clustering",
    "Major_Cluster",
    "Minor_Cluster",
]

motif_columns = [
    "Motif_Contact",
    *[f"{label}_min_A" for label in motif_labels],
]

fieldnames = (
    common_columns
    + native_property_names
    + analysis_columns
    + motif_columns
)

csv_rows = []

for record in records:
    row = {
        "Pose_ID": record["pose_id"],
        "SDF_Name": record["sdf_name"],
        "Source_File": record["source_file"],
        "Clustering_Mode": CLUSTER_MODE,
        "Included_in_Clustering": bool(record["included"]),
        "Major_Cluster": record["major_cluster"],
        "Minor_Cluster": record["minor_cluster"],
        "Motif_Contact": (
            ""
            if CLUSTER_MODE == "LIG"
            else bool(record["motif_contact"])
        ),
    }

    for prop_name in native_property_names:
        row[prop_name] = record["native_properties"].get(prop_name, "")

    for label in motif_labels:
        value = record["motif_min_distances"].get(label)
        row[f"{label}_min_A"] = (
            ""
            if value is None
            else f"{value:.6f}"
        )

    csv_rows.append(row)

# Remove columns that contain no values in any pose.
active_fieldnames = [
    fieldname
    for fieldname in fieldnames
    if any(
        row.get(fieldname, "") not in ("", None)
        for row in csv_rows
    )
]

removed_empty_columns = [
    fieldname
    for fieldname in fieldnames
    if fieldname not in active_fieldnames
]

with open(csv_path, "w", newline="", encoding="utf-8-sig") as handle:
    writer = csv.DictWriter(handle, fieldnames=active_fieldnames)
    writer.writeheader()
    writer.writerows(
        {fieldname: row.get(fieldname, "") for fieldname in active_fieldnames}
        for row in csv_rows
    )

if removed_empty_columns:
    print(
        "Removed empty CSV columns: "
        + ", ".join(removed_empty_columns)
    )

output_files = [csv_path]

if CLUSTER_MODE == "LIG":
    clustered_sdf = OUTPUT_DIR / f"{prefix}_clustered.sdf.gz"
    write_sdf_gz(
        [output_molecule(record, motif_labels) for record in records],
        clustered_sdf,
    )
    output_files.append(clustered_sdf)

else:
    contact_sdf = OUTPUT_DIR / f"{prefix}_contact.sdf.gz"
    noncontact_sdf = OUTPUT_DIR / f"{prefix}_noncontact.sdf.gz"

    write_sdf_gz(
        [
            output_molecule(record, motif_labels)
            for record in records
            if record["motif_contact"]
        ],
        contact_sdf,
    )

    write_sdf_gz(
        [
            output_molecule(record, motif_labels)
            for record in records
            if not record["motif_contact"]
        ],
        noncontact_sdf,
    )

    output_files.extend([contact_sdf, noncontact_sdf])

if zip_path.exists():
    zip_path.unlink()

with ZipFile(zip_path, "w", compression=ZIP_DEFLATED) as archive:
    for path in output_files:
        archive.write(path, arcname=path.name)

print()
print("Output files:")
for path in output_files:
    print(" ", path)
print(" ", zip_path)
````
